# Convergent genomic evolution from early to lethal HR+/HER2− metastatic breast cancer

**DOI:** 10.64898/2026.12.18.775278

**Authors:** Nolan Priedigkeit, Melissa E. Hughes, Caroline M. Weipert, Katheryn Santos, Alinés Lebrón-Torres, Stefania Morganti, Kalie Smith, Catherine E. Stever, Georgia Suggs, Ashka Patel, Gregory Kirkner, Molly Skeffington, Heather A. Parsons, Craig Snow, Eric P. Winer, Sarah L. Sammons, Sara M. Tolaney, Todd R. Golub, Daniel L. Abravanel, Rinath Jeselsohn, Nancy U. Lin

## Abstract

**BACKGROUND:** Hormone receptor-positive/HER2-negative (HR+/HER2−) metastatic breast cancer (MBC) remains largely incurable, with a clinically recognized terminal phase characterized by accelerated progression and therapeutic resistance. However, genomic studies have predominantly focused on early MBC, leaving the biology of lethal disease undercharacterized.

**PATIENTS AND METHODS:** From the prospective Dana-Farber EMBRACE cohort, we identified 57 patients with HR+/HER2− MBC who had paired plasma samples collected within 180 days of metastatic diagnosis and within 180 days of death. Samples were profiled using a >700-gene circulating tumor DNA (ctDNA) assay incorporating methylation-derived tumor fraction (TF). Paired molecular comparisons were performed in the 24 patients with TF >1% at both timepoints.

**RESULTS:** After a median of five metastatic treatment regimens, including a CDK4/6 inhibitor in 93% of patients, median TF increased from 0.8% to 29.2% in the setting of progressive therapeutic resistance. Driver alterations converged on cell-cycle (q = 0.039) and endocrine/growth-factor pathways (q = 0.16). Among patients whose early samples permitted reliable copy number assessment, arm-level karyotypes were largely retained through death, although focal driver amplifications emerged in individual patients. Hypermutation was observed in 27% of lethal samples and was predominantly APOBEC-mediated. Emergent variants were predominantly subclonal, and nearly half of patients harbored multiple driver mutations in the same gene, consistent with the emergence of independent clones, most frequently involving *ESR1*. The emergence of a new dominant clone was uncommon: 91% of clonal driver mutations detected at death were already present in the early sample when TF was sufficient for assessment. Clonal sweeps occurred in 5 of 20 assessable pairs, all of which were hypermutated or microsatellite instability (MSI)-high. Structural variants involving *ESR1*, *PTEN*, *RB1*, and *BRCA1/2* were detected almost exclusively in lethal samples, and half of patients acquired a new, almost always subclonal, actionable target.

**CONCLUSIONS:** Lethal HR+/HER2− MBC converges on shared resistance pathways through polyclonal accumulation of predominantly subclonal driver alterations rather than the emergence of a new dominant clone. Clonal sweeps were seen only in hypermutated or MSI-high tumors. This expanding heterogeneous, subclonal landscape suggests that late-line therapies directed at individual targets are unlikely to achieve durable disease control. Collectively, these findings highlight a need to eliminate disease before this increasingly intractable heterogeneity emerges or to develop therapeutic strategies that remain effective despite it.

## INTRODUCTION

Hormone receptor-positive/HER2-negative (HR+/HER2−) breast cancer, the most common breast cancer subtype, remains a leading cause of cancer mortality when it metastasizes^1^. Although sequential endocrine therapy, CDK4/6 inhibition, targeted agents, and antibody-drug conjugates have extended survival, metastatic breast cancer (MBC) remains largely incurable^2,3^. Clinicians readily recognize a terminal phase of this disease continuum, characterized by a shift from more endocrine-responsive, indolent disease, to rapidly progressive disease and profound treatment resistance—particularly in the last 6–12 months of life. Despite its clinical familiarity, the biology of this terminal transition remains largely undefined.

This gap reflects, in part, how MBC has been characterized. Landmark sequencing efforts have catalogued alterations enriched in advanced relative to primary breast cancer, including *ESR1*, *NF1*, *RB1* and *PTEN* alterations, and increased mutational and copy-number complexity^4–8^. These cohorts, however, predominantly sampled patients early in the metastatic course or at first progression, when tissue acquisition is feasible and therapy-informing. Studies of end-stage disease have largely been restricted to rapid autopsy series, which—while foundational in documenting metastatic heterogeneity— include few patients and rarely include matched samples from the start of the metastatic course^9,10^. The degree to which lethal MBC reflects early metastatic biology or a distinct state remains unresolved.

Circulating tumor DNA (ctDNA) profiling offers a practical solution to this sampling problem—it is minimally invasive, feasible in patients too ill for biopsy, integrates DNA shed from multiple metastatic sites and can be repeated across the disease course^11–14^. Contemporary hybrid-capture assays interrogate hundreds of genes across single nucleotide variants (SNVs), insertions/deletions, rearrangements and copy-number alterations (CNAs), alongside methylation-derived estimates of tumor fraction (TF) that allow comparisons to be controlled for tumor shed^15,16^. ctDNA-guided trials have already shown that emergent alterations such as *ESR1* mutations can direct therapy switching with improved outcomes^17,18^. Whether such events form part of a broader, convergent genomic program culminating in lethal disease has not been defined.

Here, we assembled a cohort of patients with HR+/HER2− MBC from the prospective Dana-Farber EMBRACE study with paired plasma anchored at the two extremes of the metastatic continuum: within 180 days of metastatic diagnosis (**Early MBC**) and within 180 days of death (**Lethal MBC**) (**Figure 1**). We aimed to (1) characterize genomic evolution across this continuum while controlling for tumor shed, (2) identify resistance pathways that converge across patients despite clinical heterogeneity, and (3) define the clonal architecture and genomic instability of terminal disease. Collectively, we show that lethal HR+/HER2− MBC acquires convergent, predominantly subclonal and frequently polyclonal resistance-pathway alterations, rather than a new dominant clone, on a background of focal copy-number change and APOBEC-associated hypermutation—with direct implications for serial ctDNA re-profiling and the design of next-generation therapeutics.

**Figure 1.**
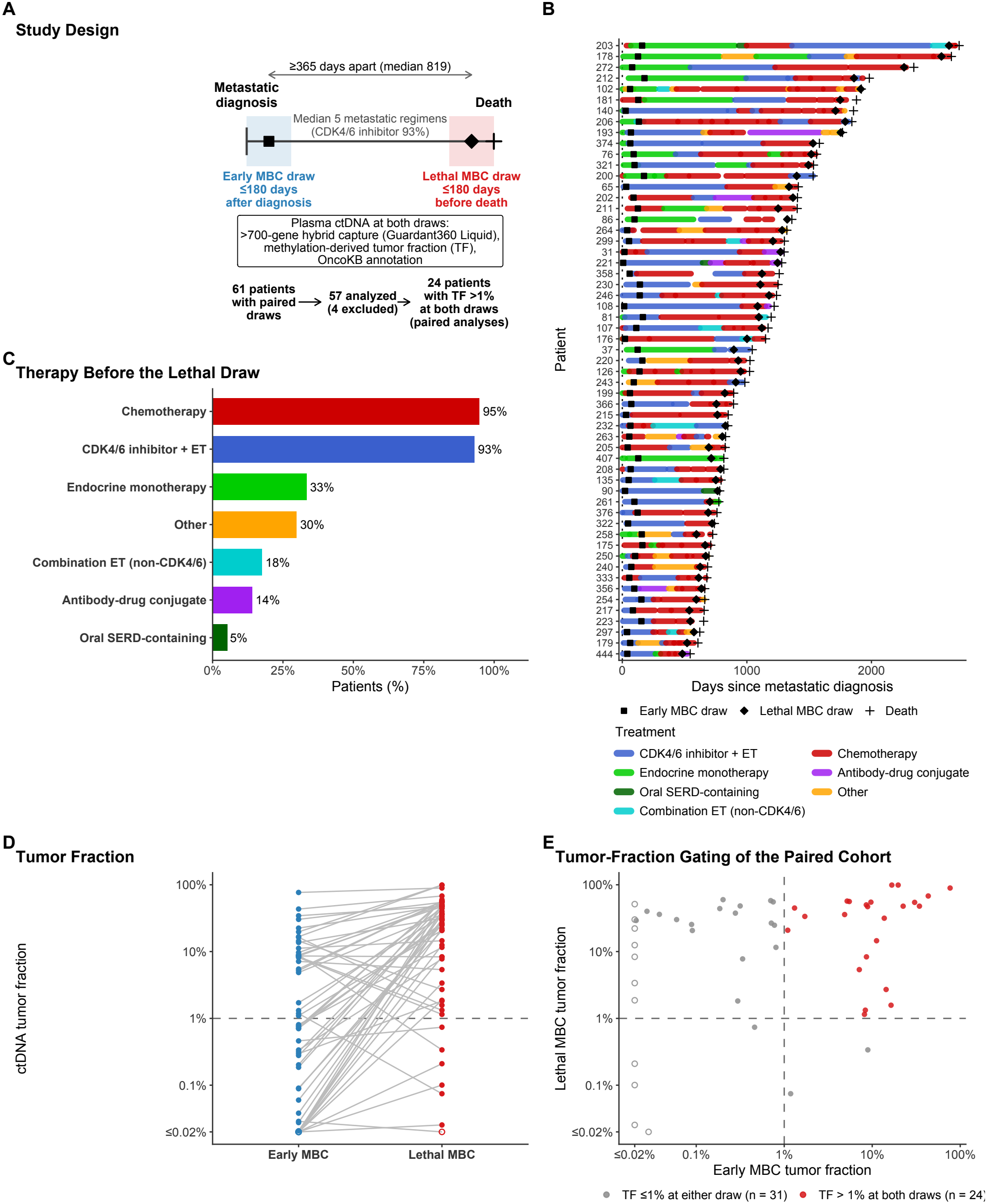
Study design, cohort and tumor fraction. **(A)** Study design: paired plasma collected within 180 days of metastatic diagnosis (Early MBC) and within 180 days of death (Lethal MBC), at least 365 days apart. **(B)** Swimmer plot of systemic therapy for each patient (n = 57) from metastatic diagnosis, with Early and Lethal MBC draws and death. **(C)** Proportion of patients receiving each therapy class before the lethal draw. **(D)** TF at the early and lethal draws in the 55 pairs with TF reported at both; dashed line, 1%; open symbols, TF ≤0.02%. **(E)** TF at both draws per patient; the 24 patients with TF >1% at both draws (red) form the paired cohort. Abbreviations: MBC, metastatic breast cancer; ET, endocrine therapy; SERD, selective estrogen receptor degrader; ctDNA, circulating tumor DNA; TF, tumor fraction.

## METHODS

### Institutional review board, cohort and inclusion criteria

Serial plasma samples linked to detailed clinical annotation were collected from patients with MBC enrolled in the EMBRACE (Ending Metastatic Breast Cancer for Everyone) cohort study at Dana-Farber Cancer Institute. Use of institutional patient data was conducted in accordance with the Declaration of Helsinki and approved by the Dana-Farber/Harvard Cancer Center Institutional Review Board (DF/HCC protocol IDs: 09-204 and 05-246); all patients provided written informed consent. We included patients with HR+/HER2− MBC with paired plasma collected within 180 days of metastatic diagnosis (Early MBC) and within 180 days of death (Lethal MBC), at least 365 days apart. Of 61 patients with paired collections, four were excluded before analysis (three for assay failure and one whose lethal draw fell outside the window upon manual review), leaving 57 patients (Supplementary Tables S1 and S2a). This was a retrospective analysis of a prospectively enrolled cohort; no randomization, blinding or power calculation was performed.

### ctDNA sequencing and driver alterations

Plasma was profiled with a hybrid-capture assay covering >700 cancer-associated genes (Guardant360 Liquid; Guardant Health)^15,16^ that reports SNVs, indels, fusions, large genomic rearrangements, CNAs, tumor mutational burden (TMB), microsatellite instability and a methylation-derived TF; alterations were annotated with OncoKB (v7.6)^19^. Assay-flagged germline and putative clonal-hematopoiesis (CH) calls, synonymous variants and short variants in eight CH-dominated genes were excluded^20,21^; germline DNA was not sequenced, so residual CH was addressed by sensitivity analyses (Supplementary Figure S1, Supplementary Table S3a–b). Focal amplifications and homozygous deletions were gene-level events, whereas broad (aneuploid) gains and copy losses with loss of heterozygosity (LOH) were analyzed per chromosome arm and not counted per gene to not overestimate the per gene calls. Driver alterations were segregated as OncoKB oncogenic, likely oncogenic or resistance-conferring short variants, structural variants (gene fusions with a named partner and large genomic rearrangements), focal amplifications and homozygous deletions, plus truncating variants in OncoKB tumor suppressors. Gene-level analyses used a prespecified universe of 134 OncoKB therapeutic Level 1–4 genes^19^ and established breast cancer drivers^4,5^. Alterations newly detected at the lethal draw are termed *emergent*; alterations detected in the early and not the lethal draw are termed *lost*.

### Tumor fraction and paired comparisons

TF was the assay’s methylation-based score, except in the one sample in which the highest somatic variant allele fraction (VAF), LOH calls and germline allelic imbalance all contradicted it (the early draw of Case 199: 77% by methylation, 6% by its mutations), where the mutation-based value was used for analyses that scale or stratify by TF (Supplementary Figure S2). Prevalence comparisons used the 24 patients with TF >1% at both draws (the *TF-gated pairs*) to limit variance in detection of alterations based on tumor shed and was also the level below which the methylation TF no longer tracked somatic VAFs. Copy-number, LOH and TMB readouts were compared only within readout-specific TF strata defined by the cohort. For each gene and five predefined resistance pathways (endocrine/growth-factor, cell cycle, DNA repair, PI3K/AKT/PTEN, chromatin modifiers), enrichment in Lethal versus Early MBC was tested per patient with the exact McNemar test and Benjamini–Hochberg correction (discovery threshold q < 0.25), calibrated against size-matched random gene sets and repeated under alternative driver definitions and TF gates (Supplementary Table S4d–g).

### Copy number, clonality and mutational processes

Within-patient copy-number change was read only in pairs with TF above the readout’s detection threshold at both draws (broad gains and focal amplifications ≥5%; LOH ≥20%), and biallelic tumor-suppressor inactivation (a homozygous deletion, or a clonal driver mutation with LOH of the same gene) in lethal samples with TF ≥20%. TMB-high status followed the assay, and APOBEC mutagenesis was assessed as the fraction of SNVs at TpCpW and by enrichment against the flanking sequence^22,23^. A cancer-cell-fraction (CCF) proxy, min(1, 2·VAF/TF), was computed for short variants and structural variants, assuming one mutant copy at a diploid locus; mutations were classified as clonal with CCF ≥0.5 and were tracked across draws as persistent, emergent or lost. Polyclonality was two or more driver mutations of the same gene whose CCFs were compatible with residence in different cells (summed CCF ≤1)^24^. A clonal sweep was at least two mutations, of any significance, clonal at death and informatively absent at the early draw, in a lethal sample with TF ≥5%. Robustness to the TF estimate, detection limit, sampling error, copy number and residual CH is reported in the Supplementary Methods and Supplementary Results.

### Further analyses

Structural variants and the protein-domain mapping of *ESR1*, *PIK3CA* and *TP53* mutations are described in the Supplementary Methods. Actionability used variant-level OncoKB levels for breast cancer^19^; late-emerging actionability was an actionable alteration at the lethal draw in a gene without one at the early draw. Cumulative endocrine and CDK4/6 inhibitor exposure was related to driver status by TF-adjusted logistic regression, and overall survival from the early draw was compared between early-TF strata with the log-rank test; all patients were deceased at data cutoff.

### Statistical analysis and reproducibility

All tests were two-sided, except the one-sided Fisher’s exact test of APOBEC enrichment and the empirical gene-set p-values (Supplementary Methods). Analyses were implemented as a single scripted pipeline in R (v4.6.0)^25^ with ggplot2 and ComplexHeatmap^26^; the code, a deidentified dataset sufficient to reproduce every result and automated checks on every reported value will accompany this manuscript at formal publication.

## RESULTS

### A paired ctDNA cohort spanning the early-to-lethal continuum of HR+/HER2− MBC

We identified 57 patients with HR+/HER2− MBC from the EMBRACE cohort with paired plasma collections anchored to both extremes of the metastatic disease course (**Figure 1A**; **Table 1**). Median age at metastatic diagnosis was 56 years (range 32–80); primary histology was invasive ductal in 67% and invasive lobular in 21%; 12% presented with *de novo* metastatic disease; and death was attributed to breast cancer in 53 patients (93%), to treatment-related toxicity in 1 and to other causes in 2, and was not recorded in 1. Early samples were drawn a median of 85 days after metastatic diagnosis (range 7–178) and Lethal samples a median of 71 days before death (range 5–153), a median of 819 days apart (range 393–2,464) (**Figure 1B**). Patients were heavily pretreated by the lethal draw, having received a median of 5 metastatic regimens (range 1–14), including chemotherapy (95%), a CDK4/6 inhibitor with endocrine therapy (93%), endocrine monotherapy (33%) and an antibody-drug conjugate (14%) (**Figure 1C**)—an exposure profile that positions the lethal timepoint as a readout of resistance to standard therapies.

**Table 1.** Clinicopathologic characteristics and therapy before the lethal draw (n = 57).

| Characteristic | n (%) or median (range) |
|---|---|
| Patients, n | 57 |
| Age at metastatic diagnosis, years | 56 (32–80) |
| <40 | 4 (7.0) |
| 40–65 | 42 (73.7) |
| >65 | 11 (19.3) |
| Female sex | 56 (98.2) |
| Race and ethnicity |  |
| Hispanic, race not reported | 1 (1.8) |
| White, ethnicity not reported | 1 (1.8) |
| White, non-Hispanic | 53 (93.0) |
| Not reported | 2 (3.5) |
| Primary histology |  |
| Invasive ductal | 38 (66.7) |
| Invasive lobular | 12 (21.1) |
| Mixed ductal/lobular | 4 (7.0) |
| DCIS | 3 (5.3) |
| Primary tumor grade |  |
| G1 | 3 (5.3) |
| G2 | 27 (47.4) |
| G3 | 24 (42.1) |
| Unknown | 3 (5.3) |
| Stage at initial diagnosis |  |
| DCIS | 3 (5.3) |
| I | 9 (15.8) |
| II | 21 (36.8) |
| III | 17 (29.8) |
| IV (de novo metastatic) | 7 (12.3) |
| ER status, metastatic biopsy |  |
| Positive | 49 (86.0) |
| Low positive | 2 (3.5) |
| Not assessed | 6 (10.5) |
| HER2 IHC, metastatic biopsy |  |
| 0 | 21 (36.8) |
| 0 or 1+ (not specified) | 12 (21.1) |
| 1+ | 8 (14.0) |
| 2+ (ISH-negative) | 7 (12.3) |
| Not assessed | 9 (15.8) |
| Metastatic regimens before the lethal draw | 5 (1–14) |
| Therapy received before the lethal draw |  |
| Chemotherapy | 54 (94.7) |
| CDK4/6 inhibitor + ET | 53 (93.0) |
| Endocrine monotherapy | 19 (33.3) |
| Combination ET (non-CDK4/6) | 10 (17.5) |
| Oral SERD-containing | 3 (5.3) |
| Antibody-drug conjugate | 8 (14.0) |
| Other | 17 (29.8) |
| Sampling intervals, days |  |
| Metastatic diagnosis to early draw | 85 (7–178) |
| Early to lethal draw | 819 (393–2,464) |
| Lethal draw to death | 71 (5–153) |
| Overall survival from metastatic diagnosis, days | 1,043 (545–2,704) |
| Cause of death |  |
| Breast cancer | 53 (93.0) |
| Other | 2 (3.5) |
| Treatment-related toxicity | 1 (1.8) |
| Not recorded | 1 (1.8) |

ET, endocrine therapy; SERD, selective estrogen receptor degrader; DCIS, ductal carcinoma in situ (initial diagnosis, with subsequent invasive metastatic recurrence); IHC, immunohistochemistry; ISH, in situ hybridization. Therapy categories are not mutually exclusive; “Other” comprises regimens outside the listed classes (e.g., PARP inhibitors, investigational agents); regimens initiated from 30 days before metastatic diagnosis through the lethal draw are counted. Race and ethnicity are as recorded in the clinical record.

### Tumor fraction rises steeply toward death

Methylation-derived TF—an aggregate measure of ctDNA shed—increased significantly from Early to Lethal MBC (median 0.8% versus 29.2% among 55 evaluable pairs; paired Wilcoxon signed-rank p = 3.1×10⁻⁸; **Figure 1D**). Lethal-draw TF was inversely correlated with time to death (Spearman rho = −0.40, p = 0.002), whereas early-draw TF was not associated with survival (log-rank p = 0.14; Supplementary Table S3c–e). Because rising shed alone increases the detection of alterations, all subsequent paired comparisons were restricted to the 24 patients with TF >1% at both draws, who did not differ from the other 33 patients in clinical characteristics or overall survival (Supplementary Table S1a–b; **Figure 1E**).

### The driver landscape expands dramatically toward death

We generated timepoint-specific driver landscapes across all 57 patients (**Figure 2**; Supplementary Table S4a–c). At the Early MBC timepoint, the landscape was consistent with prior characterizations of newly diagnosed metastatic disease: *PIK3CA* (23%), *TP53* (21%) and *CDH1* (12%) were most frequently altered, with *ESR1* drivers present in only 7% of cases. By the lethal draw, *ESR1* drivers were present in 49% of patients and *TP53* in 42%, alongside focal amplification of *FGFR1* (19%) and *CCND1* (18%), *PTEN* inactivation (19%) and *GATA3* truncations (12%); *ESR1* and *TP53* were altered predominantly by missense mutations, whereas *FGFR1*, *CCND1*, *MDM2* and *MDM4* were altered exclusively by focal amplifications (**Figure 3A**).

**Figure 2.**
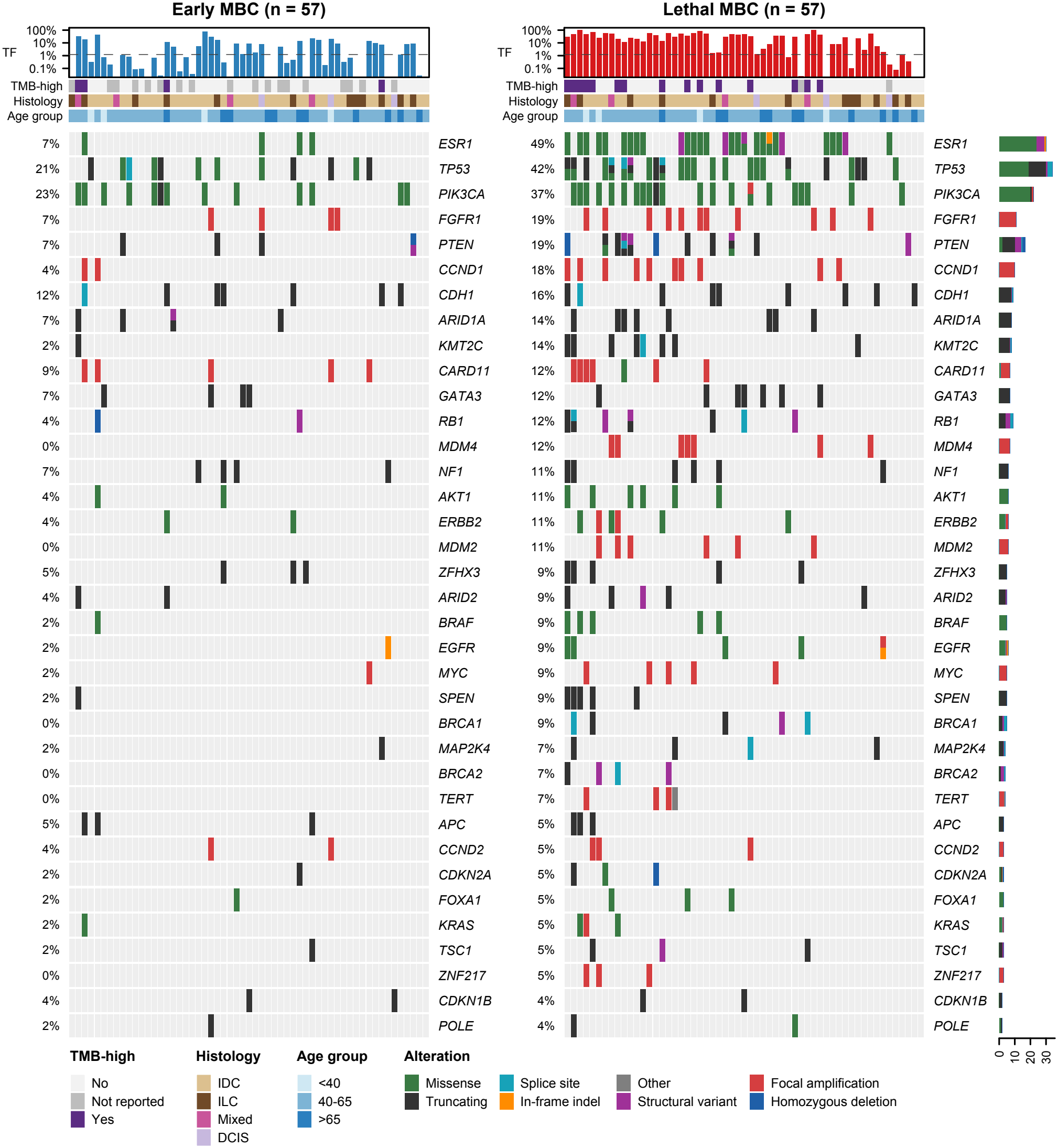
Driver landscapes of Early and Lethal MBC. Driver alterations in all gene-universe genes altered in at least 3 of 57 patients (≥5%) across the two draws, shown for all 57 patients at the early (left) and lethal (right) draws. Right-hand bars give lethal-draw counts by alteration class. Copy-number events are restricted to focal amplifications and homozygous deletions. Top tracks show tumor fraction (log scale; dashed line, 1%), TMB-high status, primary histology and age group. Abbreviations: MBC, metastatic breast cancer; TMB, tumor mutational burden; TF, tumor fraction; IDC, invasive ductal carcinoma; ILC, invasive lobular carcinoma; DCIS, ductal carcinoma in situ.

**Figure 3.**
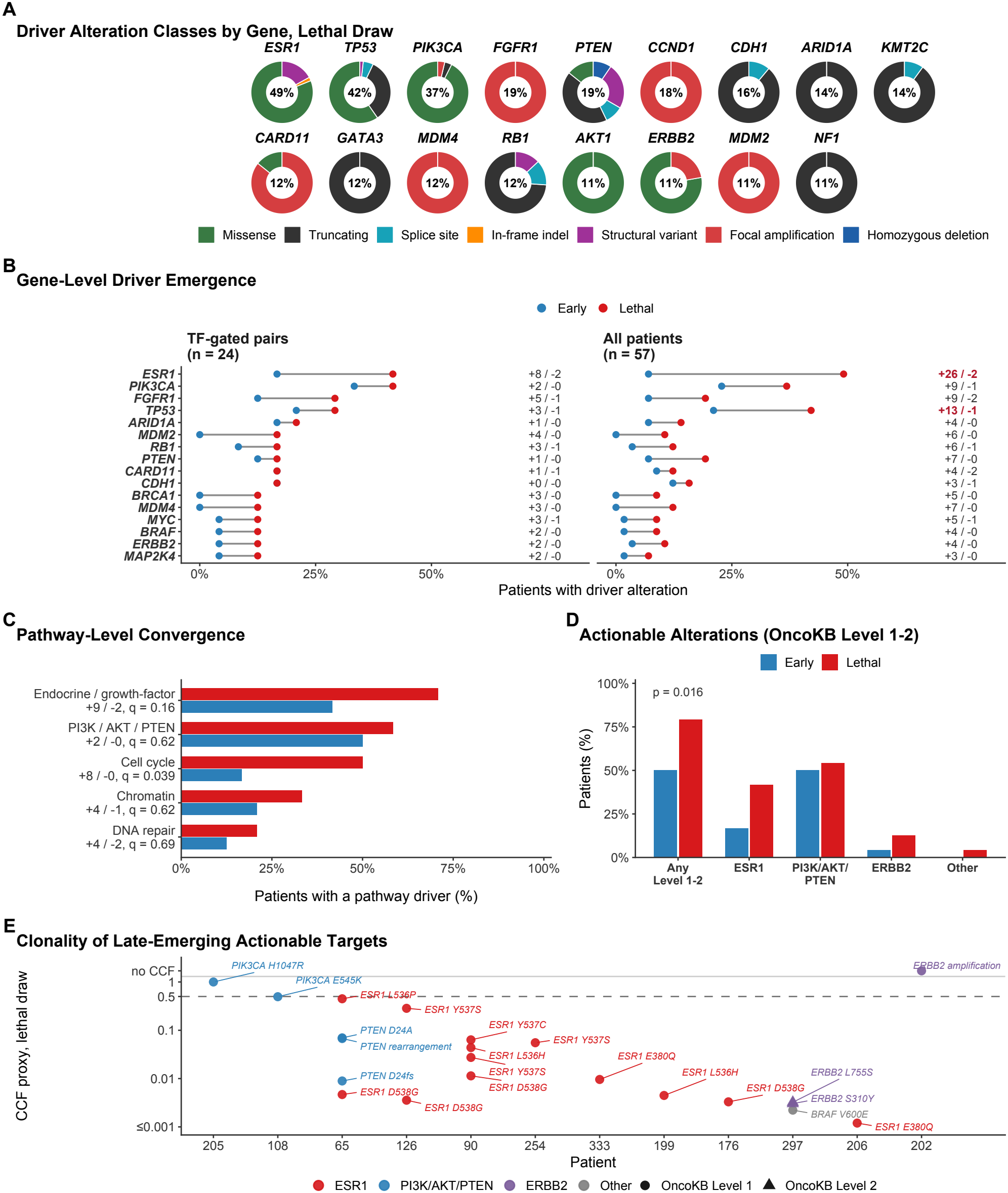
Driver composition and paired evolution. **(A)** Classes of lethal-draw driver alterations for the genes altered in ≥10% of all 57 patients. **(B)** Gene-level prevalence of driver alterations at each draw (blue, early; red, lethal) in the 24 TF-gated pairs and in all 57 patients; exact McNemar test with Benjamini–Hochberg correction; bold red, FDR q < 0.25. **(C)** Pathway-level convergence in the 24 TF-gated pairs: proportion of patients with a driver alteration in each pathway at each draw. **(D)** Proportion of the 24 TF-gated pairs with an OncoKB Level 1–2 actionable alteration at the early and lethal draws, overall and by target class. **(E)** The 22 late-emerging OncoKB Level 1–2 actionable alterations in 12 patients, one point per alteration at its CCF proxy at the lethal draw, colored by target class (circles, Level 1; triangles, Level 2); dashed line, CCF 0.5. Abbreviations: TF, tumor fraction; FDR, false discovery rate; CCF, cancer cell fraction.

### Paired analysis reveals convergent enrichment of resistance-pathway alterations in lethal disease

We tested per-gene enrichment in the 24 TF-gated pairs (exact McNemar tests with false discovery rate [FDR] correction). No individual gene reached FDR significance (**Figure 3B**; Supplementary Table S4a–c). *ESR1* showed the most frequent emergence (17% to 42%; 8 patients gained, 2 lost; p = 0.11), and in the unrestricted 57-patient cohort *ESR1* (7% to 49%; q < 0.001) and *TP53* (21% to 42%; q = 0.076) reached the discovery threshold (Supplementary Table S4d–g). Convergence instead emerged at the pathway level (**Figure 3C**; Supplementary Table S4a–c). Cell-cycle alterations rose from 17% to 50% of patients (8 gained, 0 lost; q = 0.039), comprising *RB1* inactivation in 3 patients, *MDM2* amplification in 3, and *CCND1*, *CCND2* and *CDKN2A* events—a pattern consistent with escape from CDK4/6 inhibition.

Endocrine and growth-factor bypass alterations rose from 42% to 71% (9 gained, 2 lost; q = 0.16), with *FGFR1* amplification in 5 and emergent *ESR1* alterations in 4 of the 9 newly altered patients—alongside *ERBB2*, *KRAS*, *BRAF*, *EGFR* and *NF1* events. The cell-cycle increase exceeded nearly all of 1,000 size-matched random gene sets (empirical p = 0.014), whereas the endocrine/growth-factor increase did not (empirical p = 0.13; Supplementary Table S4d–g).

PI3K/AKT/PTEN alterations were already present in half of patients at metastatic diagnosis and changed little, and DNA-repair and chromatin pathways showed no enrichment. Both pathway signals survived removal of CH-gene variants, but neither persisted under stricter TF gates, and the cell-cycle signal rested largely on TF-sensitive focal amplifications (Supplementary Figure S3, Supplementary Table S4d– g; Supplementary Results). Across the cohort, in an exploratory analysis, *ESR1* drivers at death tracked cumulative endocrine-therapy exposure (TF-adjusted odds ratio 1.24 per 100 days; p = 0.017), whereas cell-cycle drivers did not track CDK4/6 inhibitor exposure; within the 24 pairs, neither emergent class tracked exposure between draws (Supplementary Table S1c–d).

### The actionable landscape continues to expand until death

We quantified the clinical opportunity embedded in this terminal evolution. Using variant-level OncoKB levels for breast cancer, the proportion of patients with a Level 1–2 actionable alteration rose from 50% to 79% in the paired cohort (p = 0.016; **Figure 3D**) and from 35% to 75% across all 57 patients (Supplementary Table S5). Half of paired patients (12 of 24; 32 of all 57 patients, 56%) gained a new actionable target absent at the early draw, most often *ESR1* (8 of 24), followed by PI3K/AKT/PTEN and *ERBB2* alterations. Importantly, however, of 21 late-emerging targets with a measurable CCF (median 0.011, range 0.001–1.0), only one was clonal, and in 10 of 11 evaluable patients every new target was subclonal (**Figure 3E**).

### Copy-number remodeling and hypermutation mark the lethal genome

Copy-number and LOH calls were strongly TF-dependent: LOH was called in no sample with TF ≤10% and in every sample above 40% (Supplementary Figure S4A; Supplementary Table S6a–f). Because 20 of the 24 paired early draws had TF below 20%, naive paired comparisons of copy number largely reflect detection (broad gains and LOH, counted once per arm, made up 21% of emergent events; Supplementary Figure S4B), so we read copy-number change only where both draws could detect it, placing each patient’s early and lethal profiles side by side (**Figure 4A–B**).

**Figure 4.**
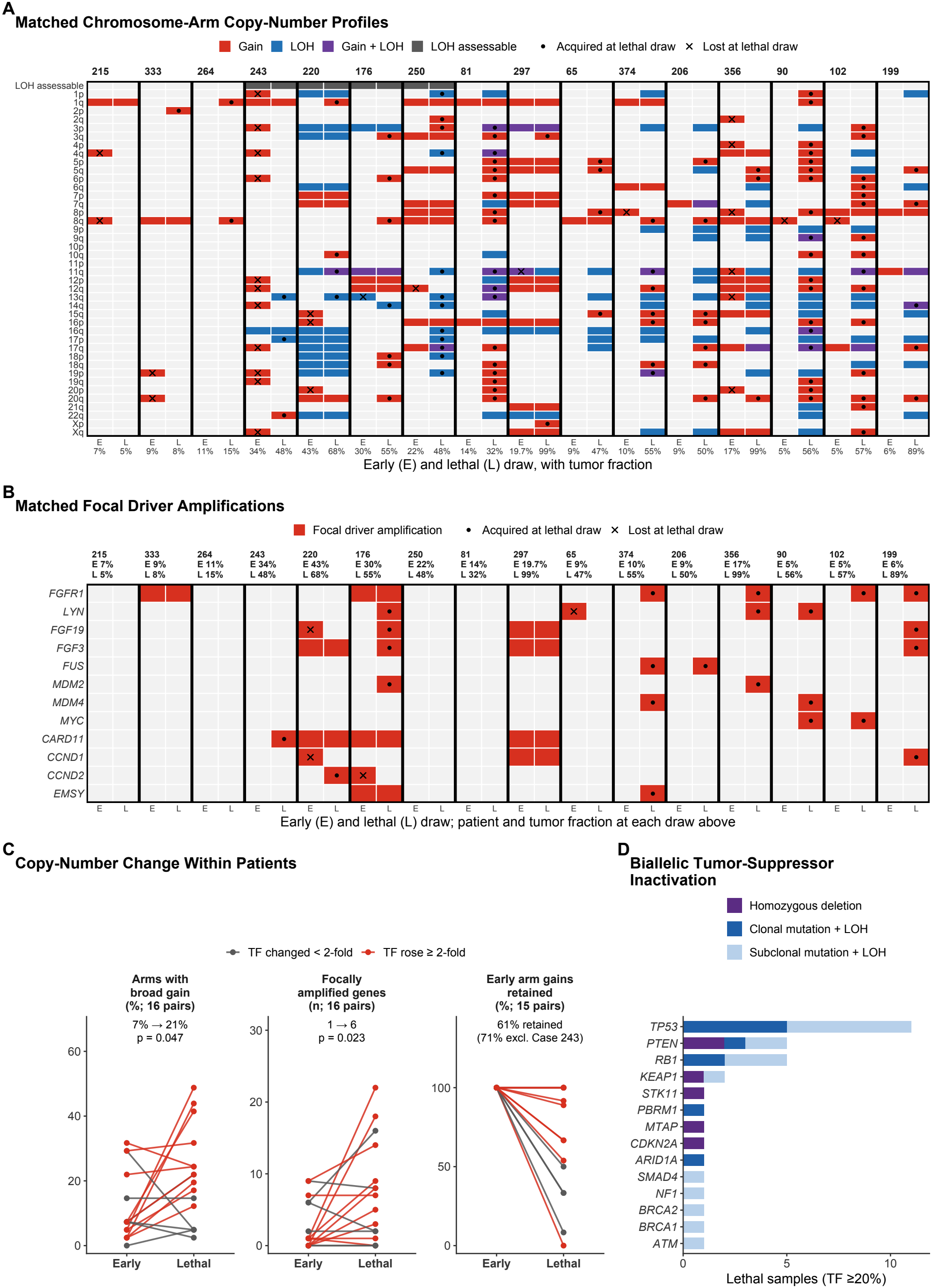
Copy-number remodeling of the lethal genome. **(A)** Matched chromosome-arm copy-number profiles in the 16 TF-gated pairs with TF ≥5% at both draws. For each patient, the early (E) and lethal (L) draws sit side by side; red, broad gain; blue, copy loss with LOH; purple, both; grey cells in the top strip mark the 4 pairs in which LOH could be assessed at both draws (TF ≥20%); a dot marks an event acquired at the lethal draw and a cross an event lost. **(B)** Matched focal driver amplifications in the same 16 pairs, for genes amplified in at least two of them. **(C)** Copy-number change within patients from the early to the lethal draw, one line per patient: percentage of assessed chromosome arms with a broad gain, number of focally amplified genes and percentage of early-draw arm gains still present at death; lines are red when tumor fraction rose at least twofold between draws. **(D)** Biallelic tumor-suppressor inactivation at the lethal draw by gene and mechanism among the 34 lethal samples with TF ≥20%: homozygous deletion, LOH with a clonal driver mutation (CCF ≥0.5), and LOH with only a subclonal mutation. Abbreviations: TF, tumor fraction; LOH, loss of heterozygosity; CCF, cancer cell fraction.

With an appropriate TF to assess copy number alterations in each draw, the early arm-level karyotype was largely retained: 45 of 74 arm gains present at the early draw in the 16 eligible pairs (61%; 71% outside the MSI-high Case 243, whose lethal clone replaced the early karyotype) and 15 of 16 early LOH events were still present at death (**Figure 4A**, **4C**). The copy-number changes that differed consistently in the lethal draw were focal and patient-specific: *FGFR1*, *MDM2*, *MDM4* and *MYC* amplifications were newly detected in individual patients, most in pairs whose early TF was below 20% (**Figure 4B**), and in the 4 pairs in which LOH could be assessed at both draws, 14 arm-level LOH events were acquired and 1 lost. Cohort-wide burden, however, tracked detection: the rise in focally amplified genes (median 1 to 6 in the 16 pairs with TF ≥5% at both draws; p = 0.023) and in broad arm gains (7% to 21% of arms; p = 0.047) both followed the rise in TF (Spearman rho = 0.74 and 0.72), broad gains did not rise in the 6 pairs whose TF was stable, and focal burden did not rise in the 4 pairs with TF ≥20% at both draws (median 6 to 5; **Figure 4C**; Supplementary Results). Biallelic tumor-suppressor inactivation in the dominant clone—a homozygous deletion, or a clonal driver mutation with LOH—was present in 11 of 34 lethal samples with TF ≥20% (32%), most often of *TP53*, *PTEN* and *RB1*, and 8 more carried LOH with only a subclonal mutation (**Figure 4D**; Supplementary Table S6a–f). At matched TF, copy-number burden did not differ between draws, LOH calls were corroborated by germline allelic imbalance, and the lethal karyotype recapitulated prior reports of luminal breast cancer (Supplementary Table S6a–f).

Hypermutation was likewise a feature of the lethal genome. Fifteen of 55 evaluable lethal samples (27%) were TMB-high, compared with 4 of 39 (10%) early samples, and 12 of 34 versus 1 of 5 at matched TF ≥20% (TF-adjusted odds ratio 1.7, q = 0.65; **Figure 5A**; Supplementary Tables S6b and S6g–i).

**Figure 5.**
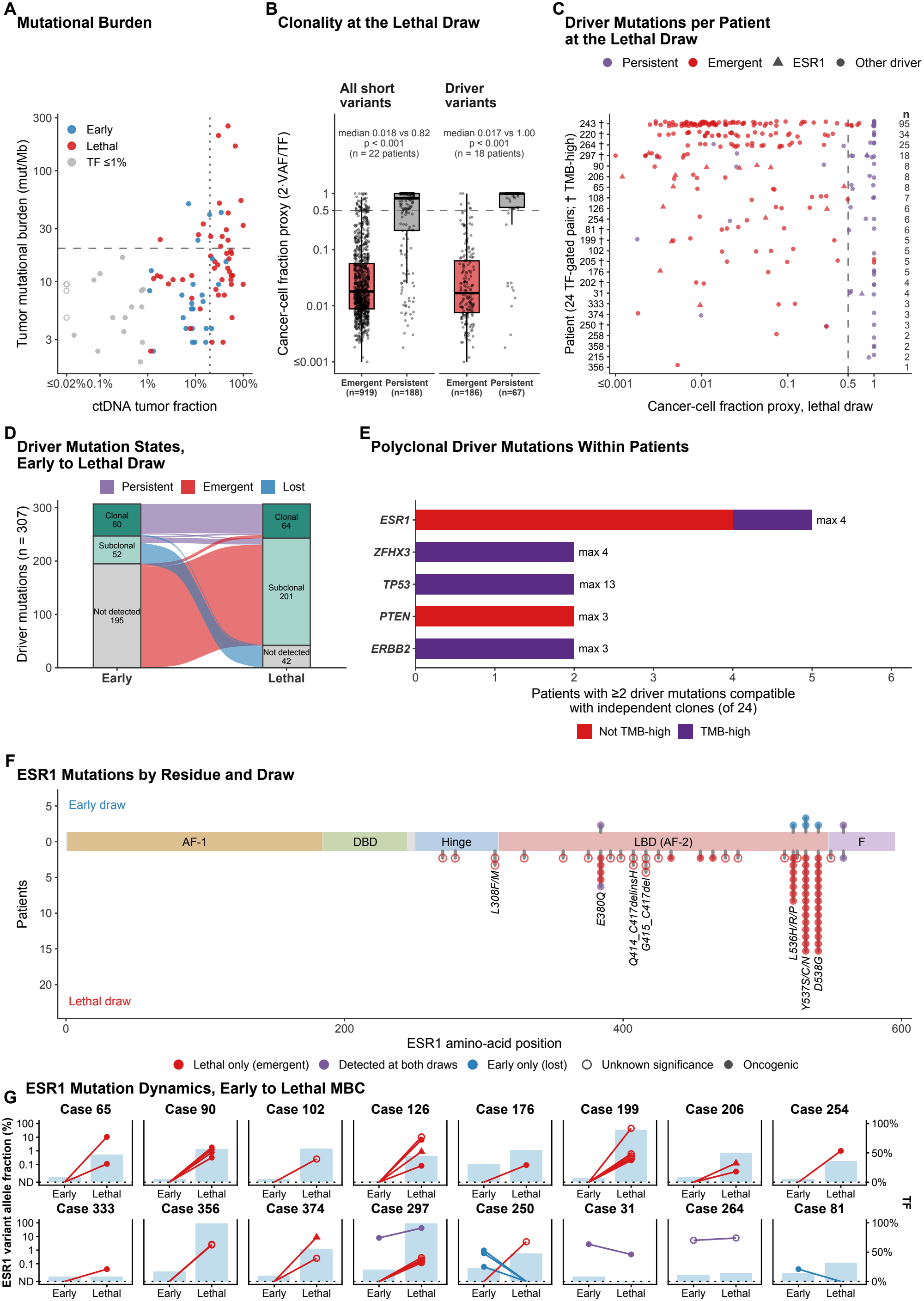
Hypermutation and the subclonal, polyclonal architecture of lethal disease. **(A)** Tumor mutational burden versus tumor fraction for the 91 samples with both (grey, the 18 samples with TF ≤1%; blue, early; red, lethal); dashed line, 20 mutations/Mb (TMB-high); dotted line, the 20% TF threshold of the matched comparison; open symbols, TF ≤0.02%. **(B)** Cancer-cell fraction (CCF) proxy (min(1, 2·VAF/TF)) of short variants at the lethal draw in the paired cohort, emergent versus persistent (detected at both draws), for all short variants and for driver variants; p, patient-level paired Wilcoxon test; dashed line, CCF 0.5. **(C)** Every driver mutation (short variant or structural variant) per patient at the lethal draw by CCF in the 24 TF-gated pairs: persistent (purple) and emergent (red); *ESR1* mutations as triangles; dashed line, CCF 0.5; †, TMB-high lethal sample. **(D)** State of each of the 307 driver mutations at the early and lethal draws (boxes: dark green, clonal, CCF ≥0.5; light green, subclonal; grey, not detected), with the flows between states colored by fate (purple, persistent; red, emergent; blue, lost). **(E)** Genes with two or more distinct driver mutations in the same lethal sample whose CCFs are compatible with independent subclones, shown for genes with this pattern in at least two patients, by number of patients and TMB-high status. **(F)** *ESR1* short variants in all 57 patients by residue, one dot per patient and mutation, early draw above and lethal draw below the protein, colored by pattern across draws (red, lethal only; purple, both draws; blue, early only; filled, OncoKB oncogenic; open, unknown significance). **(G)** *ESR1* mutation dynamics in the 16 TF-gated patients with an *ESR1* alteration (40 mutations and fusions): one line per mutation (red, emergent; purple, detected at both draws; blue, lost; filled circle, oncogenic; open circle, unknown significance; triangle, fusion) on a log scale of allele fraction (ND, not detected), with tumor fraction at each draw as light blue bars (right axis). Abbreviations: VAF, variant allele fraction; TF, tumor fraction; TMB, tumor mutational burden; CCF, cancer cell fraction; ctDNA, circulating tumor DNA; MBC, metastatic breast cancer; AF-1 and AF-2, activation functions 1 and 2; DBD, DNA-binding domain; LBD, ligand-binding domain.

Hypermutated lethal samples showed a C>T/C>G-dominant spectrum, with 36% of SNVs in the APOBEC TpCpW context versus 11% in TMB-low samples (p = 0.001) and formal APOBEC enrichment in 10 of the 14 with at least 10 C>T/C>G SNVs (Supplementary Figure S5); one patient was MSI-high at both draws. Notably, hypermutated samples contributed 82% of all emergent short variants in the paired cohort, yet emergent variants were not more often in APOBEC context than persistent variants (30% versus 25%; p = 0.17).

### Emergent resistance is a subclonal, polyclonal fringe rather than a new dominant clone

The paired design and methylation-estimate of TF enabled us to ask not only which alterations emerge, but at what clonal fraction—and where the clones that dominate lethal disease came from. Emergent short variants at the lethal draw were markedly more subclonal than persistent variants (variant-level median CCF 0.018 versus 0.82; patient-level 0.020 versus 0.63, paired p < 0.001; **Figure 5B**; Supplementary Table S7a–e). This contrast held for driver variants alone, at copy-neutral loci, after excluding hypermutated samples, and among the 43% of emergent variants that would have been detectable at the early draw (Supplementary Table S7a–e).

Tracking all 307 driver mutations across draws showed that late resistance rarely produced new clonal drivers (**Figure 5C–D**; Supplementary Table S7a–e). Of 64 clonal driver mutations at death, 58 (91%) were already present at the early draw, and in 19 of 21 patients with a clonal driver at death every clonal driver had been present early. Conversely, tracked early minor subclones rarely became the lethal clone: of 52 driver mutations subclonal at the early draw, 39 (75%) were undetectable at death and only 3 became clonal, whereas 55 of 60 early clonal mutations persisted as clonal. To ask how often the dominant clone itself was replaced, we extended this tracking to every short variant and structural variant, of any significance (Supplementary Table S7f–g). A clonal sweep—at least two mutations clonal at death whose absence at the early draw was assessable with some degree of confidence based on TF— occurred in 5 of the 20 pairs with lethal TF ≥5%, and in all five the lethal sample was hypermutated or MSI-high (5 of 9 versus 0 of 11; p = 0.008). The definition is easier to meet when mutations are many, and retention of the early clone did not differ between these pairs and the others. In four the sweeping clone still carried mutations clonal at the early draw; in the fifth, Case 205, clonal *PIK3CA* H1047R (VAF 62%) and *TP53* R248L dominated the lethal sample, yet the early draw (TF 1.7%) yielded no somatic calls. The driver results held under every sensitivity analysis, whereas the sweep count fell to 4 at a 0.5% detection limit or without Case 205 and to 2 or 3, without a significant link to hypermutation, under cruder mutation-based TF estimates (Supplementary Table S7a–g). The 195 emergent driver mutations instead formed a thin fringe—median CCF 0.019, with 160 (82%) below 0.1—and patients carried a median of 5 driver mutations at death, 4 of them subclonal.

This fragmentation was mirrored by parallel evolution within patients—multiple mutations of the same gene whose CCFs were compatible with independent clones. Eleven of 24 patients (46%), including 7 of 15 without hypermutation, harbored two or more driver mutations of the same gene with CCFs compatible with independent clones, most frequently *ESR1* (5 patients, up to 4 concurrent oncogenic mutations; **Figure 5E**; Supplementary Table S7h). The count was unchanged after excluding *TP53*, which can harbor therapy-related CH, or persistent variants whose VAF did not scale with TF (Supplementary Results). *BRCA1/2* reversions emerged in two patients. The lethal *ESR1* repertoire was overwhelmingly acquired. Across all 57 patients, *ESR1* mutations mapped almost entirely to the ligand-binding domain— D538G in 14 patients at death versus 1 at the early draw, Y537S in 8 versus 0—with a recurrent in-frame deletion of unknown significance, G415_C417del, in two. In the 16 TF-gated patients with an *ESR1* alteration, 33 of 40 distinct mutations and fusions (83%) were detected only at the lethal draw and *ESR1* driver mutations were almost uniformly subclonal (median CCF 0.011). *ESR1* fusions (7 patients, 12%) were detected only at the lethal draw, although at the early draws’ tumor fractions only one of the 11 fusion events would have been estimated to be detectable based on the cohort data, and coexisted with *ESR1* point mutations in four (**Figure 5F–G**; Supplementary Tables S2b and S7i). *PIK3CA* hotspot mutations, by contrast, were present early and persisted, and *TP53* mutations were largely private (Supplementary Figure S6). By end of life, resistance is not a single lesion to be targeted but an ecosystem of independently evolved lineages.

### Structural variants of ESR1, PTEN, RB1 and BRCA1/2 are a feature of lethal disease

Structural variants—gene fusions and large genomic rearrangements—are reported by the assay used and have historically been technically challenging to detect with SNV-centered analyses and technologies (**Figure 6A**; Supplementary Table S2b). Fifty-eight were detected in 27 patients (47%), 47 only at the lethal draw, in the genes that dominated the short variant landscape. *ESR1* fusions were found in 7 patients (partners including *CCDC170*, a recurrent fusion enriched in endocrine-resistant luminal B disease^27^), *PTEN* in 4, *RB1* in 3 and *BRCA1/2* in 4, including three reversion events in two patients—with structural variants of potentially druggable kinase genes (*RET*, *NTRK3*, *ROS1*, *ERBB2*, *FGFR1*, *MERTK*, *ABL1* and *NRG1*) identified in 8 patients at death (a fusion with a named partner in 6, OncoKB-annotated in 4). They accounted for 6% of driver events at death and were mostly subclonal (median CCF 0.10).

**Figure 6.**
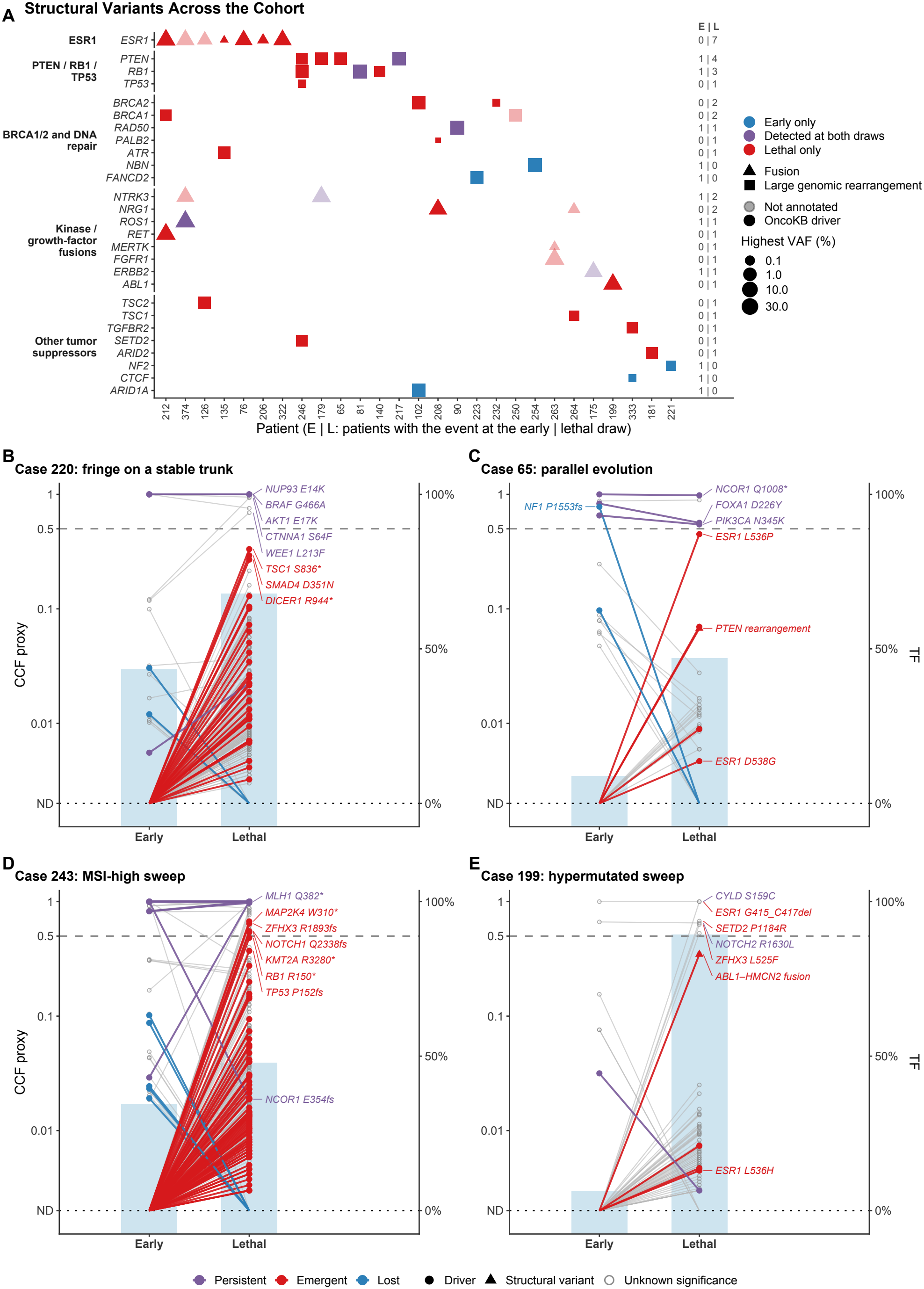
Structural variants and patterns of evolution. **(A)** Structural variants across the cohort, one symbol per patient and gene (triangle, gene fusion; square, large genomic rearrangement; blue, early draw only; purple, detected at both draws; red, lethal draw only; symbol size, highest allele fraction; solid, OncoKB driver; faded, not annotated); numbers at right (E | L) give the patients with a structural variant of the gene at the early and lethal draws. **(B–E)** Trajectories of every short variant and structural variant from the early to the lethal draw in four TF-gated pairs, one line per mutation on a log scale of the CCF proxy (ND, not detected): drivers colored by fate (purple, detected at both draws; red, emergent; blue, lost); variants of unknown significance in grey; circles, short variants; triangles, structural variants; dashed line, CCF 0.5; light blue bars, tumor fraction at each draw (right axis). **(B)** Case 220, an emergent fringe on a stable trunk. **(C)** Case 65, parallel evolution. **(D)** Case 243 (MSI-high), a sweep within a retained trunk. **(E)** Case 199, a sweep within a retained trunk. Three further cases are shown in Supplementary Figure S7A–C. Abbreviations: TF, tumor fraction; CCF, cancer cell fraction; VAF, variant allele fraction; MSI, microsatellite instability.

### Individual trajectories illustrate subclonal diversification, parallel evolution, and clonal sweeps

Four patients with informative early draws exemplify the evolutionary patterns observed (Figure 6B–E). In Case 220, an emergent subclonal fringe of 30 driver mutations, including seven *SMAD4* and six *TSC1* alterations, accumulated around a stable *AKT1* E17K/BRAF G466A trunk. Case 65 demonstrated parallel evolution, with loss of an early clonal *NF1* frameshift and emergence of distinct *ESR1* and *PTEN* lesions. Two cases illustrated clonal sweeps: in MSI-high Case 243, an *MLH1* Q382* subclone (CCF 0.03) expanded to clonality, acquiring 17 new clonal mutations as the *NCOR1* E354fs lineage collapsed; in Case 199, a hypermutated descendant of the dominant early clone expanded to clonality, carrying the recurrent *ESR1* G415_C417del alteration. Three additional cases (Cases 205, 212, and 374) are shown in Supplementary Figure S7A–C. The most extreme example of intrapatient heterogeneity was MSI-high Case 243, in which a single lethal sample harbored up to 15 alterations in one gene (*RB1*); these are detailed mutation by mutation in Supplementary Figure S7D–E and Supplementary Table S7h. The numerous low-VAF *TP53* mutations in Case 264 may, in part, reflect CH.

### A lethal sample dominated by a subclonal driver fringe

To further show how this heterogeneity presents in one patient, we examined the lethal sample with the most OncoKB Level 1–2 driver mutations (Case 297; **Figure 7**). At a TF of 99% and thus maximal sensitivity to detect variants, it carried 47 short variants: 13 were clonal, all already clonal at the early draw, including *PIK3CA* H1047R and E365K and *ESR1* E380Q (**Figure 7A**). The other 34 were subclonal, none above 3.6% VAF. Of its 8 Level 1–2 mutations, 5 (*ERBB2* L755S and S310Y, *BRAF* V600E, *ESR1* L469V and *PIK3CA* E453Q) were each present in fewer than 1% of cancer cells, alongside 5 further *ESR1* ligand-binding domain mutations of unknown significance (**Figure 7B**). This fringe turned over between draws: 33 subclonal variants of the early draw were undetectable at death and 26 new variants had appeared. Focal amplifications, including *CCND1*, were largely retained (**Figure 7C**), as were broad gains (12 chromosome arms at the early and 13 at the lethal draw) and LOH (4 arms at both draws).

**Figure 7.**
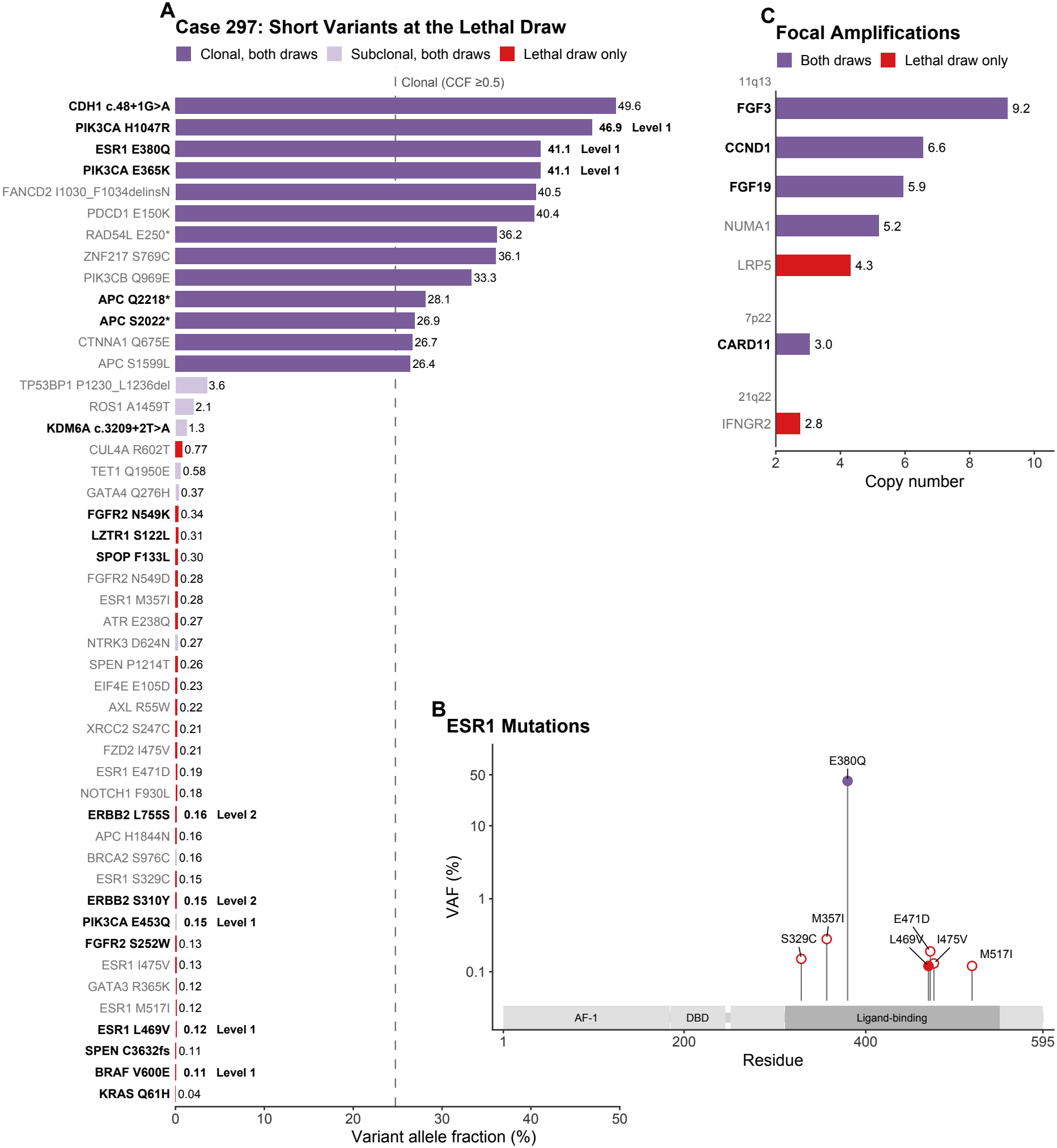
Heterogeneity within a single patient at death. **(A)** Every short variant at the lethal draw of Case 297 by variant allele fraction; purple, detected at both draws (dark, clonal; light, subclonal); red, lethal draw only; bold, driver alterations, with OncoKB Level 1–2 alterations labeled; dashed line, CCF 0.5. **(B)** *ESR1* mutations by residue (filled, oncogenic; open, unknown significance). **(C)** Focal amplifications at the lethal draw by copy number, grouped by locus; bars start at 2 copies; purple, called at both draws; red, lethal draw only; bold, driver. Abbreviations: VAF, variant allele fraction; CCF, cancer cell fraction; AF-1, activation function 1; DBD, DNA-binding domain.

## DISCUSSION

By anchoring paired ctDNA profiling to the two extremes of the metastatic continuum—metastatic diagnosis and the final months of life—this study provides a systematic genomic portrait of the lethal transition in HR+/HER2− MBC. Five principal findings emerge. First, resistance converges. Across patients, lethal disease was enriched for cell-cycle and endocrine/growth-factor alterations, with *ESR1* the most frequent emergent driver. Second, this resistance accrued as a subclonal, polyclonal fringe rather than as a new dominant clone—emergent driver mutations were overwhelmingly minor subclones, nearly half of patients carried multiple mutations of the same gene compatible with independent clones, and nine of ten clonal driver mutations at death had been present at the early draw, consistent with the founding drivers that metastases share in tissue and autopsy studies^8–10^. Third, the copy-number genome shares this architecture: where the early draw could properly assess it, the arm-level karyotype was largely retained at death and the changes that were acquired were focal and patient-specific. Fourth, roughly one in four lethal samples is hypermutated, predominantly through APOBEC mutagenesis, and these samples supplied most of the fringe and the only clonal sweeps. Fifth, structural variants of *ESR1*, *PTEN*, *RB1* and *BRCA1/2*, which this assay can assess and may have been historically missed by prior technologies, were detected almost exclusively at the lethal draw. Lethal HR+/HER2− MBC thus appears not as a stochastic endpoint but as a convergently evolved state with predictable pathway biology yet a remarkable degree of subclonal heterogeneity of unpredictable allelic composition.

The cell-cycle convergence, comprising *RB1* inactivation, *MDM2*, *CCND1* and *CCND2* amplification and *CDKN2A* loss, is consistent with the selective pressure of CDK4/6 inhibition, received by 93% of patients before the lethal draw. These findings extend trial-embedded and cohort analyses of CDK4/6 inhibitor resistance^28–30^ by showing that such lesions become common by end of life, together with *FGFR1* amplification, an established mediator of CDK4/6 inhibitor and endocrine resistance^31^. Attribution is nonetheless limited—exposure was near-uniform, the signal rested largely on TF-dependent focal amplifications, and it did not track the duration of CDK4/6 inhibitor exposure. Even so, therapies requiring intact RB or persistent cyclin D–CDK4/6 dependence, including next-generation CDK inhibitors, may face a very challenging target landscape in late-line disease given the degree of subclonal resistance mechanisms present.

In parallel, *ESR1* alterations emerged in a third of paired patients, were polyclonal in several and—across the full cohort—tracked cumulative endocrine-therapy exposure, recapitulating sequential endocrine escape^4,32,33^ alongside *ERBB2*, *NF1*, *EGFR* and *BRAF* events. Half of patients gained a new OncoKB Level 1–2 target absent at the early draw, most often *ESR1* mutations addressable with oral selective estrogen receptor degraders (SERDs)^34^, followed by PI3K/AKT/PTEN alterations^35,36^, providing a direct genomic rationale for ctDNA re-profiling at each progression—with one important qualification: almost every late-emerging target was a seemingly minor subclone. Trials that acted on ctDNA *ESR1* mutations switched therapy on any newly detected mutation, largely regardless of its clonal fraction^17,18^. Whether benefit extends to a minor subclone among other resistant lineages in late-line disease is untested. *ESR1* fusions, which can truncate the ligand-binding domain and confer ER-directed therapy resistance^37,38^, were detected in 12% of patients, exclusively in samples collected at death, but would have rarely been detectable at the lower tumor fractions observed in earlier draws. In four patients, the *ESR1* fusions co-occurred with *ESR1* point mutations, suggesting that SERD-sensitive point mutations and potentially SERD-insensitive fusions of *ESR1* can co-exist within a single patient.

The copy-number findings reinforce this architecture. Where the early draw could detect it based on TF, the luminal-like karyotype^39,40^ of lethal disease—1q, 8q and 20q gain and 11q, 16q and 17p loss—was already present and largely retained to death, yet acquired changes tended to be focal and patient-specific, including amplification of *FGFR1*, *MDM2* and *MDM4*—loci that likely mediate CDK4/6 inhibitor and endocrine resistance. We did, however, find that two major cautions apply to any longitudinal ctDNA study of copy number—counting arm-scale events per gene manufactures spurious enrichment, and apparent cohort-wide acquisition from low-shed early draws, of broad gains and focal amplifications alike, could be more a sensitivity of detection phenomenon rather than acquired biology. Whether focal remodeling reflects ongoing chromosomal instability^41,42^ or selection among pre-existing karyotypes might not be easy to resolve from plasma if TFs differ substantially.

The prevalence of hypermutation in lethal samples, predominantly APOBEC-associated, is consistent with the enrichment of APOBEC signatures in metastatic relative to primary breast cancer^5,6,43^ and with APOBEC3B as a driver of endocrine resistance and subclonal diversification^44–46^. Hypermutated samples seemed to generate most emergent short variants and the most extreme examples of multiple mutations of one gene, yet emergent mutations were not preferentially in APOBEC context. In other words, hypermutation appears to raise the supply of variants rather than to generate specific resistance mutations, at least in this cohort. A quarter of patients were TMB-high at death, a state in which pembrolizumab has shown activity in heavily pretreated breast cancer^47^. Whether this represents a more artificial increase due to increased sensitivity of next-generation assays and profound tumor shed of multiple independent clones—or individual tumor deposits that may be responsive to immune checkpoint inhibition—should be investigated more thoroughly.

The clonal architecture findings have the most direct therapeutic implications. At the resolution of plasma sequencing, lethal resistance arose from clones that were not visible at diagnosis—whether generated later or present below detection—and it took the form of parallel evolution, with nearly half of patients dying with multiple mutations of the same gene compatible with independent clones, as also seen for co-occurring *ESR1* mutations in cross-sectional ctDNA studies^14,48,49^. Cross-sectional ctDNA series report similar late-line prevalences of *ESR1* alterations and actionable targets—what the paired, lethal-anchored design with TF estimate adds is the provenance and clonal fraction of each alteration, which prevalence alone cannot reveal. The emergence of *BRCA1/2* reversions in two patients further illustrates therapy-driven selection^50–52^.

By end of life, many of the accessible resistance routes seem to have been explored by some clone. Therapeutically, this implies, first, that targeting any single late-emerging alteration is unlikely to provide durable control—because each lesion marks one minor clone among many—and the greatest leverage may lie earlier in the disease course, before this heterogeneity has a chance to accumulate. Second, to achieve durable control with late-line therapeutics, they likely will need to act independently of genomic diversity—such as antibody-drug conjugates that target tumor-enriched antigens, immunotherapeutic approaches in hypermutated disease, or more innovative methods^53^ that can better exploit truncal, clonally stable features—which these data show are already defined in the early metastatic disease draw.

The exceptions, in which a new clone took over, are instructive. Clonal sweeps were uncommon, and every one occurred in a hypermutated or MSI-high tumor, where the supply of variants is largest. Structural variants deserve emphasis because panels often omit them—nearly half of patients carried one, four fifths only at death (though mostly below what the early draws could detect; Supplementary Table S2b), including *ESR1* fusions^27^, *PTEN* and *RB1* rearrangements, *BRCA1/2* reversions, and kinase fusions that are targets of approved agents in other cancers.

The explosion of diversity at death should also be interpreted against its clonal structure—a ctDNA sample integrates shedding from every lesion, so a mutation clonal within one metastasis but absent from others reads as subclonal, whereas in a single-site biopsy it would appear clonal. Tissue-based studies^4–8^ sample one lesion; autopsy series^9,10^ and liquid-versus-tissue comparisons^54,55^ show that ctDNA captures what biopsies miss, so the subclonal, polyclonal picture here is likely the more faithful whole-patient description—and the clonal fraction of a target in plasma, not merely its presence, should possibly inform late-line decisions.

Several limitations of this study should be acknowledged. By design, patients survived at least one year between draws, so the most rapidly lethal disease is not represented, and few had received antibody-drug conjugates (14%) or oral SERDs (5%) before the lethal draw—reflecting the years over which paired samples accrued. To be more rigorous with our calls, the paired TF-gated cohort (n = 24) is modest and limited to the higher-shed patients, and the FDR threshold is discovery-oriented, so single-gene effects were underpowered and validation in independent serial-ctDNA cohorts is warranted. Low early-draw TF limits sensitivity—thus emergent mutations may have expanded from clones below detection, the CCF proxy (cruder for structural variants and blind to ploidy) and the clonal threshold are simply approximations, the methylation TF can disagree with the mutation data in individual samples, and only five early samples had TF high enough for LOH to be properly assessed. The structural-variant and sweep analyses are exploratory. Driver annotation draws on knowledge bases curated mostly from earlier disease, rare recurrent variants of unknown significance such as *ESR1* G415_C417del merit further functional study (Supplementary Table S2c) and without germline sequencing, low-VAF lethal-only variants may include therapy-related CH.

In summary, lethal HR+/HER2− MBC is a convergently evolved disease state, enriched for cell-cycle and endocrine bypass alterations, marked by focal, patient-specific late copy-number change and APOBEC-associated hypermutation. Lethal MBC is defined by a profound degree of subclonal, polyclonal heterogeneity—that likely would defy single-target therapeutics—rather than by a new dominant clone, with clonal sweeps related to hypermutated disease. These findings collectively support routine ctDNA re-evaluation across the disease course given acquired actionable alterations (although they will likely be subclonal), favor developing more innovative strategies to target truncal alterations defined by the early draw, and soberingly reveal an untenably heterogeneous terminal genomic landscape that next-generation therapeutic strategies must anticipate, prevent, or overcome.

## Data Availability

Case-level clinical annotations, all somatic and assay-flagged putative clonal-hematopoiesis ctDNA calls with annotations, systemic therapy intervals, and sample-level tumor fraction, TMB and MSI generated for this study are provided in the Supplementary Tables (Supplementary Tables S1, S2a, S3a–b and S6g). Individual-level institutional data from Dana-Farber Cancer Institute are not publicly posted due to patient privacy and data use restrictions but may be made available in deidentified form upon reasonable request, subject to approval by the Dana-Farber/Harvard Cancer Center (DF/HCC) governance processes and applicable IRB protocols. The analysis code that regenerates every figure, table and number in this manuscript from the deidentified input tables will be deposited in a public repository at formal publication.

## Artificial Intelligence Usage

AI large language models and tools (*OpenAI, Anthropic*) were used for improved clarity and textual organization of the manuscript and for agentic code generation and review. All scientific content, interpretations and conclusions were generated, reviewed and verified by the authors—who take full responsibility for the accuracy of the manuscript.

## Author Contributions

Conceptualization (NP, MEH, NUL); resources (CMW, RJ, NUL); formal analysis (NP, CMW, RJ, NUL); supervision (NP, RJ, NUL); funding acquisition (NP, NUL); investigation, validation, visualization, methodology (all authors); writing - original draft (NP, NUL); writing - review and editing (all authors).

## FUNDING/Acknowledgements

This study and key authors were supported by the Susan G. Komen Foundation, Breast Cancer Research Foundation, American Association for Cancer Research (AACR), ASCO Conquer Cancer Foundation, Lubin Family Foundation, Elaine and Eduardo Saverin Foundation, Pan-Mass Challenge, and Guardant Health. Guardant Health had no role in study design, interpretation, or conclusions of this study. The authors thank the patients and advocates who selflessly contribute to translational research efforts, as well as the research teams and core resources of the Dana-Farber Cancer Institute, Broad Institute, and Brigham and Women’s Hospital.

## SUPPLEMENTARY MATERIALS

- The Supplementary Material contains the Supplementary Methods, Supplementary Results, legends of Supplementary Figures S1–S7 and titles of Supplementary Tables S1–S7.
- Supplementary Tables S1–S7 are provided as one workbook.

