## Supplementary Material for "Convergent genomic evolution from early to lethal HR+/HER2−metastatic breast cancer"

Contents: Supplementary Methods; Supplementary Results; Supplementary Figure legends (Figures S1–S7); Supplementary Tables (S1–S7, provided as one workbook with a Key sheet). References are listed at the end of this document.

**SUPPLEMENTARY METHODS**

**1. Cohort assembly and clinical annotation**

Patients with HR+/HER2− metastatic breast cancer (MBC) enrolled in EMBRACE with plasma collected within 180 days of metastatic diagnosis (Early MBC) and within 180 days of death (Lethal MBC), separated by at least 365 days, were identified. Of 61 patients with paired collections, three were excluded for assay failure and one because the lethal draw fell more than 180 days before death, yielding 57 cases (114 samples).

Clinical annotations (age, sex, race, ethnicity, primary histology, grade, stage, metastatic estrogen receptor/progesterone receptor/human epidermal growth factor receptor 2 [ER/PR/HER2] status, cause of death) were abstracted from the medical record; the analytic dataset retains only ages, intervals in days and categorical descriptors. Systemic therapy regimens were abstracted with start and stop dates and expressed in days relative to metastatic diagnosis. Regimens initiated from 30 days before metastatic diagnosis (to capture treatment of de novo metastatic disease started before formal documentation of metastasis) through the day of the lethal draw were counted as metastatic regimens before the lethal draw; regimen classes were CDK4/6 inhibitor-containing, endocrine monotherapy, combination endocrine therapy without a CDK4/6 inhibitor, oral selective estrogen receptor degrader (SERD)-containing, chemotherapy, antibody-drug conjugate and other.

**2. ctDNA profiling and variant processing**

Plasma circulating tumor DNA (ctDNA) was profiled with a hybrid-capture next-generation sequencing assay covering >700 genes (Guardant360 Liquid; Guardant Health)^1,2^ that reports single nucleotide variants (SNVs), insertions/deletions (indels), fusions, large genomic rearrangements (LGRs), copy-number alterations (CNAs), tumor mutational burden (TMB) with a categorical TMB-high call, microsatellite instability (MSI) and a methylation-derived tumor fraction (TF).

Calls flagged by the assay as germline (n = 1,449) or putative clonal hematopoiesis (CH) (n = 244) were excluded from somatic analyses, as were synonymous variants. Short variants in eight genes whose plasma variants arise predominantly from clonal hematopoiesis (*DNMT3A*, *TET2*, *ASXL1*, *PPM1D*, *JAK2*, *SRSF2*, *U2AF1*, *CBL*) were also excluded when not flagged by the assay (n = 32); for example, a *TET2* nonsense variant was detected at 14–18% variant allele fraction (VAF) in a patient whose TF was ≤2%, which is incompatible with tumor origin. *ATM*, *CHEK2* and *SF3B1*, which are also altered by CH but are relevant to breast cancer, were retained and addressed by sensitivity analysis.

This left 5,232 somatic calls (2,384 short variants, 64 fusions/LGRs and 2,784 CNAs). Three samples without a reported methylation TF were excluded from TF-dependent analyses. Genomic coordinates are GRCh37; reference alleles of all SNVs were confirmed against the GRCh37 reference sequence. No white-cell (matched normal) DNA was sequenced: germline status relied on the assay’s germline filter, and CH on its CH flags, the gene exclusion above and the screens in Sections 7b and 9d. For sensitivity analyses, CH-capable genes were canonical CH-associated genes on the panel, including the breast-relevant *TP53*, *ATM* and *CHEK2*^3^, together with *KMT2D* (43 genes in all, among them *NF1*, *BRAF* and *KRAS*).

**2b. Concordance of the methylation tumor fraction**

Because the CCF proxy, the detectability rules and the copy-number strata all divide by or stratify on TF, a wrong TF would misclassify clonality and detectability, so each TF was checked against independent evidence. The methylation TF was compared in every sample with three readouts that do not depend on it: the highest short-variant VAF (TF/2 for a clonal heterozygous mutation at a diploid locus, approaching TF with loss of heterozygosity [LOH]), LOH calls (made in 72% of samples at 20–40% TF and in all samples above 40%) and germline SNP allelic imbalance (Section 7).

Variants whose VAF did not scale with a fourfold change in TF in either direction (the screen of Section 7b) and genes focally amplified in the sample were not used when testing whether the highest VAF exceeded the TF. The methylation TF was replaced only when all three readouts contradicted it—TF ≥20%, no short variant above TF/4, no LOH call and no arm imbalanced by half the deviation expected for a single-copy loss—by twice the highest remaining VAF. This applied to one sample, the early draw of Case 199 (methylation TF 76.7%; highest VAF 3.2%, *CYLD* S159C; no LOH call; maximum arm imbalance 3.9 VAF points against 31 expected), whose TF became 6.3%.

The replacement was used by every analysis that scales or stratifies by TF (cancer cell fraction [CCF] proxy, detectability, and the copy-number, LOH and TMB strata); gating, Figures 1 and 2 and the survival analyses used the methylation TF as reported, and the 24 TF-gated pairs are the same under either value. Weaker discordances were flagged and kept: the lethal draw of Case 333 (TF 8.3%, no short variant above TF/4, but seven broad gains), and nine samples whose highest VAF exceeded 1.2 × TF, among them the early draws of Cases 220 and 258 in the paired cohort, consistent with TF underestimation or LOH at the locus (Supplementary Table S3e).

**3. Copy-number subtypes**

The assay classifies each CNA call by subtype. Of 2,317 amplification calls, 1,915 were broad (aneuploid) amplifications, low-amplitude gains consistent with chromosome-arm-scale copy gain, and 402 were focal amplifications; of 467 deletion calls, 457 were copy losses with LOH and 10 were homozygous deletions. Focal amplifications and homozygous deletions were treated as gene-level events. Broad gains and LOH were never counted as gene-level alterations; instead, each gene was assigned to a chromosome arm using its NCBI cytoband (org.Hs.eg.db), and a sample was considered to carry a gain or LOH of an arm when any gene on that arm carried the corresponding call. Forty-one arms carried at least one call.

**4. OncoKB annotation and alteration tiers**

Every somatic alteration was annotated through the OncoKB web API (data version v7.6; tumor type breast cancer, OncoTree code BRCA)^4^: short variants by protein change (with variant consequence and protein position), splice-site and promoter variants by genomic change (GRCh37), CNAs by gene and direction, and fusions/LGRs as structural variants (fusions as functional fusions, intragenic LGRs as deletions). Only gene and alteration descriptors were transmitted. Annotations returned include oncogenicity, mutation effect, and highest sensitive and resistance therapeutic levels.

*Driver alterations* (primary definition, n = 802) comprised (i) alterations annotated by OncoKB as oncogenic, likely oncogenic or resistance-conferring, restricted to short variants, fusions with a named partner gene (fusions to intergenic regions were excluded), LGRs annotated by the assay as deleterious, focal amplifications and homozygous deletions (n = 753); and (ii) truncating variants (nonsense, frameshift, canonical splice donor/acceptor; stop-loss and start-loss variants excluded) in genes classified in the OncoKB cancer gene list as tumor suppressors, including genes with a dual oncogene/tumor-suppressor role (n = 49 additional calls: *GATA3* 10, *NF1* 7, *CIC* 5, *POLH* 3 and 24 calls in 18 other genes; 27 of the 49 arose in TMB-high samples, 15 in the microsatellite-unstable Case 243, so this component also admits some hypermutation-associated frameshifts).

The second component was added because variant-level annotation leaves some truncations unclassified: OncoKB returned “Unknown” for 10 of 11 *GATA3* frameshift calls, which cluster in the C-terminal zinc-finger and terminal exons characteristic of breast cancer, and for *NF1* truncations distal to approximately codon 1,550. Two sensitivity definitions were analyzed: *OncoKB-annotated variants only* (component i) and *any alteration in an OncoKB cancer gene* (any non-synonymous short variant, fusion/LGR, focal amplification or homozygous deletion in one of the OncoKB cancer genes, variants of unknown significance included; n = 2,514). *Gene-level alterations* (any non-synonymous short variant, fusion/LGR, focal amplification or homozygous deletion in any gene) were used for clonality analyses and as a further sensitivity definition. Events flagged by the assay as reversions (*BRCA1*/*BRCA2*) were excluded from all definitions and reported separately.

Alterations detected at the lethal draw but not at the early draw in the same patient were termed *emergent* (short variants and structural variants matched at the variant level; focal copy-number events at the gene and class level; broad gains and LOH at the chromosome-arm level).

**5. Gene universe and pathways**

Gene-level analyses considered 134 genes: OncoKB therapeutic Level 1–4 genes from the OncoKB actionable-genes list, a curated list of breast cancer drivers, and canonical HR+ breast cancer drivers^5,6^: *ABL1*, *AKT1*, *ALK*, *APC*, *ARAF*, *ARID1A*, *ARID1B*, *ARID2*, *ATM*, *ATR*, *ATRX*, *AURKA*, *BARD1*, *BLM*, *BRAF*, *BRCA1*, *BRCA2*, *BRIP1*, *CARD11*, *CBFB*, *CCND1*, *CCND2*, *CCND3*, *CCNE1*, *CDH1*, *CDK12*, *CDK4*, *CDK6*, *CDKN1B*, *CDKN2A*, *CHEK1*, *CHEK2*, *CREBBP*, *CTCF*, *EGFR*, *ERBB2*, *ERBB3*, *ERCC2*, *ESR1*, *EZH2*, *FANCA*, *FANCL*, *FAT4*, *FBXW7*, *FGFR1*, *FGFR2*, *FGFR3*, *FGFR4*, *FLI1*, *FLT3*, *FOXA1*, *GATA3*, *H3-3A*, *H3C2*, *H3C3*, *HRAS*, *IDH1*, *IDH2*, *INPP4A*, *JAK2*, *KDM6A*, *KIT*, *KMT2A*, *KMT2C*, *KMT2D*, *KRAS*, *MAP2K1*, *MAP2K2*, *MAP2K4*, *MAP3K1*, *MDM2*, *MDM4*, *MET*, *MLH1*, *MRE11*, *MTAP*, *MTOR*, *MYC*, *NBN*, *NCOR1*, *NF1*, *NF2*, *NPM1*, *NRAS*, *NRG1*, *NTRK1*, *NTRK2*, *NTRK3*, *PAK1*, *PALB2*, *PARP1*, *PDGFB*, *PDGFRA*, *PDGFRB*, *PIK3CA*, *PIK3R1*, *PLK2*, *POLD1*, *POLE*, *PPP2R1A*, *PTCH1*, *PTEN*, *RAD51B*, *RAD51C*, *RAD51D*, *RAD54L*, *RAF1*, *RARA*, *RB1*, *RET*, *RFWD2*, *RHOA*, *RICTOR*, *ROS1*, *RUNX1*, *SF3B1*, *SMARCA4*, *SMARCB1*, *SPEN*, *SRSF2*, *STAG2*, *STK11*, *TBX3*, *TERT*, *TET2*, *TP53*, *TSC1*, *TSC2*, *U2AF1*, *WT1*, *ZFHX3*, *ZNF217*, *ZNF703*, *ZRSR2*.

Pathways were defined a priori as: endocrine/growth-factor (*ESR1*, *ERBB2*, *NF1*, *EGFR*, *BRAF*, *KRAS*, *FGFR1*, *FGFR2*, *FGFR4*); cell cycle (*RB1*, *CDKN2A*, *CCND1*, *CCND2*, *CCNE1*, *CCNE2*, *CDK4*, *CDK6*, *MDM2*); DNA repair (*ATM*, *BRCA1*, *BRCA2*, *NBN*, *RAD51B*, *RAD51C*, *RAD51D*, *BRIP1*, *CDK12*, *PALB2*, *CHEK2*); PI3K/AKT/PTEN (*PIK3CA*, *PTEN*, *AKT1*, *TSC2*); and chromatin (*ARID1A*, *ARID1B*, *ARID2*, *CREBBP*, *KMT2D*, *SMARCA4*).

**6. Paired enrichment analyses**

Paired comparisons used the 24 patients with TF >1% at both draws; their clinical characteristics and overall survival were compared with those of the other 33 patients (Wilcoxon rank-sum and Fisher’s exact tests; Cox regression; Supplementary Table S1b). The 1% gate limits the difference in detection sensitivity between the draws and is the level below which the methylation TF was not quantitative (R11); it reduces, but does not remove, that difference.

For each gene (or pathway, or arm event), presence was tabulated per patient and timepoint and enrichment tested with the exact McNemar test, a two-sided binomial test of the discordant pairs (patients gaining versus losing the feature) (continuity-corrected results are reported alongside). P-values were adjusted with the Benjamini–Hochberg procedure across features with at least one event (65 genes in the 24 pairs, 83 in all 57 patients; five pathways), and false discovery rate (FDR) q < 0.25 was used as a discovery threshold.

*Alternative definitions.* Gene- and pathway-level enrichment was repeated with seven alteration definitions: driver alterations (primary); OncoKB-annotated variants only; any alteration in an OncoKB cancer gene; all gene-level alterations; gene-level alterations plus broad gains; gene-level alterations plus LOH; and all calls including broad gains and LOH.

*Pathway specificity.* Because alterations accumulate across the genome as tumor fraction and mutation burden rise, a pathway could appear enriched without pathway-specific selection. For each pathway of *k* genes and each alteration definition, 1,000 random sets of *k* genes were drawn (seed 2026) from OncoKB cancer genes with at least one event under that definition in the 24 paired patients, excluding all pathway genes, so that every random gene could contribute an event, and tested in the same pairs. The empirical p-value was (1 + number of random sets with p ≤ observed p) / 1,001. It is the share of random gene sets of the same size whose paired test was at least as extreme as that of the pathway. As sensitivity analyses, genes were sampled with probability proportional to the number of patients altered (prevalence-weighted), and from all OncoKB cancer genes with any call. This was repeated for the primary, OncoKB-only and any-alteration definitions.

*TF gates.* Gene- and pathway-level analyses were repeated with TF gates of 0.5%, 2% and 5% and without a gate (all 57 patients).

*Detectability-aware analysis.* To use all 55 patients with a TF at both draws while accounting for low early TF, discordant patients were counted only when the discordance was informative. A lethal-only short variant or structural variant was informative if its lethal VAF scaled by the ratio of early to lethal TF reached the nominal detection limit (0.25% VAF), that is, if it would have been detectable at the early draw had it been present at the same cancer-cell fraction; a lethal-only focal CNA was informative if early TF was ≥20%. For example, a mutation at 2% VAF in a lethal sample with 40% TF would be expected at 0.1% VAF at an early TF of 2%, below the 0.25% limit, so its absence at the early draw is uninformative. Early-only alterations were assessed symmetrically. Exact McNemar tests were applied to informative discordant pairs.

*Robustness.* Pathway analyses were repeated using only short variants and structural variants (the readouts least dependent on TF), after removing all short variants in canonical CH genes (*DNMT3A*, *TET2*, *ASXL1*, *PPM1D*, *JAK2*, *SF3B1*, *SRSF2*, *U2AF1*, *CBL*, *CHEK2*, *ATM*)^3,7^, after restriction to patients whose death was attributed to breast cancer, and after excluding patients with a TMB-high lethal sample.

**6b. Therapy exposure and driver status**

For each patient, days on endocrine-containing regimens (endocrine monotherapy, combination endocrine therapy, CDK4/6 inhibitor-containing and oral SERD-containing) and on CDK4/6 inhibitor-containing regimens were computed from the treatment table as the union of overlapping regimen intervals, (i) between the early and lethal draws in the 24 TF-gated pairs and (ii) from metastatic diagnosis to the lethal draw in all 57 patients, as absolute days and as a fraction of the window.

Exposure was related to emergent *ESR1* and cell-cycle driver status (pairs) and to driver presence at the lethal draw (all 57) with Wilcoxon rank-sum tests and logistic regression of driver status on exposure (per 100 days) adjusted for log_10_ lethal-draw TF (Supplementary Table S1c–d). The treatment table records regimen classes, not individual drugs, so aromatase inhibitors and fulvestrant cannot be separated and PARP-inhibitor or platinum exposure cannot be identified; these analyses are exploratory.

**7. Copy number and LOH**

*Detection by tumor fraction.* For every sample, the presence of at least one short variant, broad gain, focal CNA, LOH call and TMB-high call was tabulated across TF bins (≤1%, 1–5%, 5–10%, 10–20%, 20–40%, >40%).

*Comparisons within TF strata.* Readouts were compared between early and lethal samples only among samples above readout-specific thresholds: broad-gain burden (arms with a broad gain) at TF ≥5%; focal CNA burden (genes with a focal amplification or homozygous deletion), LOH burden (genes and arms with LOH) and TMB-high status at TF ≥20%. For each readout, a Poisson (counts) or logistic (TMB-high) regression of the readout on timepoint and log_10_ TF was fitted, and inference for the timepoint effect used cluster-robust (CR1 sandwich) standard errors with patient as the cluster, because some patients contributed samples to both timepoints; this also accommodates overdispersion. Unadjusted Wilcoxon rank-sum or Fisher’s exact tests are reported alongside.

Per-arm event frequencies were compared within the same strata with exact Cochran–Mantel–Haenszel tests stratified by TF bin (5–20%, 20–40% and >40% for broad gains; 20–40% and >40% for LOH), which condition on TF and remain valid when a stratum contains no early events. Pairing of draws within patients is not accounted for in these per-arm tests. P-values were Benjamini–Hochberg (BH)-adjusted across the readouts and, for the per-arm tests, across all arm events of both classes, and q < 0.25 was the discovery threshold.

*Within-patient remodeling in detectability-eligible pairs.* Because detection, not biology, dominates paired copy-number comparisons when early TF is low, within-patient change was read only in TF-gated pairs with TF at or above the readout’s detection threshold at both draws: broad gains and focal amplifications at ≥5% (16 pairs), LOH at ≥20% (4 pairs; focal amplifications were also summarized at ≥20% as a sensitivity analysis).

For each pair, arm events (gains, LOH) or focally amplified genes were classified as acquired (lethal draw only), lost (early draw only) or persistent; counts per draw were compared with paired Wilcoxon tests; and, to separate acquisition from detection, pairs whose TF changed less than twofold were summarized separately from pairs in which TF rose at least twofold, with the Spearman correlation between the number of acquired events and the log TF ratio (Supplementary Table S6e). Burden per draw was summarized as the fraction of the 41 assessed chromosome arms with a broad gain (16 pairs) or with a gain or LOH (the 4 LOH-assessable pairs) and as the number of focally amplified genes.

Retention was the fraction of events present at the early draw that were still present at the lethal draw (arm gains in the 16 pairs, LOH in the 4 LOH-assessable pairs, focal amplifications in the 16 pairs), reported overall, excluding the MSI-high patient (Case 243, whose lethal clone replaced the early clone), and, excluding that patient, among pairs with early TF ≥20%. Gains and losses of focal driver amplifications were also tabulated per gene in the 16 pairs, with the counts across all 24 pairs alongside, and the focal burden was recounted as chromosome arms carrying a focally amplified gene, so that co-amplified neighbors count once.

*Germline allelic-imbalance validation.* Loss of one copy of an arm in the tumor moves the VAF of inherited heterozygous variants on that arm away from 50%, increasingly so as tumor fraction rises, which checks the assay’s LOH calls independently. Heterozygous germline SNVs reported by the assay (VAF 10–90%) were assigned to chromosome arms, and the median of |VAF − 50%| was computed per sample and arm (only these aggregates are retained in the analysis dataset). Expected deviations at tumor fraction *p* are 1/(2 − *p*) − 0.5 for single-copy loss with LOH, *p*/2 for copy-neutral LOH, and (1 + *p*)/(2 + *p*) − 0.5 for single-copy gain. Observed and expected deviations were compared in samples with TF ≥20%.

*Biallelic tumor-suppressor inactivation* was defined, for OncoKB tumor-suppressor genes, as a homozygous deletion or a clonal driver short variant or structural variant (CCF proxy ≥0.5 for the most clonal of the gene’s driver mutations in the sample) accompanied by an LOH call of the same gene in the same sample (the assay’s own biallelic annotation was not sufficient), and was summarized among lethal samples with TF ≥20%; LOH with only subclonal mutations was reported separately, because an LOH clone and a minor-subclone or CH mutation need not share cells. Two distinct mutations in the same gene were not considered biallelic because phase cannot be determined; such cases were classified with the CCF-based test in Section 9.

**7b. Tumor-fraction scaling screen for unflagged clonal hematopoiesis**

A tumor-derived variant’s VAF should rise in proportion to tumor fraction between draws, whereas a variant from clonal hematopoiesis (CH) is independent of TF. For every short variant detected at both draws with TF >0 at both (253 somatic variants not flagged by the assay, across all 57 patients), the VAF ratio (lethal/early) was compared with the TF ratio. Variants were testable when TF rose at least 4-fold (n = 127) and were classified as CH-like when their VAF rose at most 1.5-fold. The assay’s own putative-CH calls detected at both draws served as a positive control. CH-like somatic variants were removed in sensitivity analyses of *TP53* enrichment and polyclonality (Supplementary Table S3a–b, Supplementary Figure S1B). The screen cannot assess variants detected only at the lethal draw, including 39 driver variants in CH-prone genes (TP53, ATM, CHEK2, KMT2D and SF3B1 together with the eight excluded genes) at VAF <1%; it also flags tumor subclones that contracted between draws, so CH-like status is not proof of CH.

Pathway and gene enrichment were repeated after removing the CH-capable genes from the pathway gene sets, after removing short variants below 1% VAF in CH-capable genes, after removing every short variant in CH-capable genes, and after removing every short variant below 1% VAF in any gene; *TP53* variants at the lethal draw were tabulated in patients with three or more, with VAF, CCF proxy, APOBEC context and the chemotherapy regimens received before the lethal draw.

**8. Mutational processes**

TMB-high status followed the assay’s categorical call. For each SNV, the trinucleotide context was obtained from the GRCh37 reference (BSgenome.Hsapiens.UCSC.hg19) and reported on the pyrimidine strand. SNVs consistent with APOBEC3A/B mutagenesis were defined as C>T or C>G substitutions at TpCpW motifs (W = A or T)^8,9^, and the APOBEC fraction was computed per sample; samples with fewer than five SNVs were excluded from the medians and the comparison. APOBEC fractions of TMB-high and TMB-low lethal samples were compared with a Wilcoxon rank-sum test, and the substitution and trinucleotide context of the ESR1 driver SNVs at the lethal draw was tabulated.

APOBEC enrichment was computed per sample with a method adapted from Roberts et al.^8^: E = (C>T/C>G mutations at TpCpW / all C>T/C>G mutations) / (TCW sites / C sites), where sites were counted on both strands in the ±20-bp flanks (GRCh37) of all of the sample’s SNVs, rather than of mutated cytosines only; a one-sided Fisher’s exact test compared mutation and site counts, p-values were BH-adjusted across samples with at least 10 C>T/C>G mutations, and a sample was APOBEC-enriched when q < 0.05 and, as an added requirement, E ≥2 (Supplementary Table S6g–i, Supplementary Figure S5); To ask whether APOBEC mutagenesis generates the emergent mutations, the fraction of SNVs in APOBEC context (C>T or C>G at TpCpW) was compared between emergent and persistent SNVs at the lethal draw in the paired cohort with Fisher’s exact test, overall, among driver SNVs and within TMB-high and TMB-low lethal samples, and at the patient level by a paired Wilcoxon test of per-patient APOBEC fractions among patients with at least three SNVs of each kind.

**9. Clonality, polyclonality and clonal sweeps**

For SNVs and indels at the lethal draw in the paired cohort, a CCF proxy was computed as min(1, 2·VAF/TF), assuming heterozygous variants at diploid loci; the same proxy was applied to structural variants using the assay’s rearrangement allele fraction, for which the assumption is cruder. Because the methylation TF is a fraction of molecules, 2·VAF/TF equals CCF × 2*m*/ψ at a locus carrying the tumor’s average copy number ψ with *m* mutant copies: it is exact for one mutant copy in a diploid tumor or two in a genome-doubled tumor, reads 0.5 for a clonal single-copy mutation acquired after genome doubling, and exceeds 1 (and is capped) with LOH or gain of the mutant allele.

Variants detected at both draws (same protein or nucleotide change) were classified as persistent and the remainder as emergent. Because variant-level contrasts pool variants across patients and are dominated by hypermutated samples, the primary comparison was patient-level: the per-patient median CCF of emergent and of persistent variants was compared with a paired Wilcoxon test across patients with both; variant-level Wilcoxon rank-sum tests are reported alongside. Five subsets were analyzed: all short variants; driver variants; variants that would have been detectable at the early draw had they been present at the lethal CCF (expected early VAF = lethal VAF × early TF / lethal TF ≥ 0.25%), together with all persistent variants; copy-neutral loci (no broad gain, LOH, focal amplification or homozygous deletion of the gene in the sample); and samples that were not TMB-high. The CCF of emergent driver variants was also compared with that of the other emergent short variants.

Polyclonality was defined as two or more distinct driver short variants or structural variants of the same gene in one lethal sample that could reside in different cells. By the pigeonhole principle, two alterations whose CCFs sum to more than 1 must co-occur in at least some cells (a cis double mutation, compound heterozygous biallelic inactivation, or a second alteration acquired within an existing clone); a gene was therefore considered polyclonal only when at least one pair of its mutations had CCF proxies summing to ≤1, and other genes with multiple mutations were classified as alterations within shared cells. This test establishes compatibility with independent subclones, not proof; read-level phasing is not available from the assay output, and copy-number gain of the locus inflates VAF, making the test conservative.

*ESR1–MAPK co-occurrence.* MAPK-pathway genes were *ERBB2*, *NF1*, *KRAS*, *HRAS*, *NRAS*, *BRAF*, *MAP2K1* and *EGFR*. Co-occurrence of *ESR1* and MAPK-pathway driver alterations at the lethal draw was tested with Fisher’s exact test at two levels, any driver alteration and clonal alterations (CCF proxy ≥0.5; focal amplifications have no CCF and enter only the first level), with the expected number of co-occurrences under independence.

*Variants of unknown significance.* Short variants in OncoKB cancer genes that met no driver criterion were characterized at the lethal draw (all 57 patients) by the fraction arising in TMB-high samples, the fraction of SNVs in APOBEC (TpCpW) context, VAF, and recurrence of the same protein change in at least two patients. *ESR1* mutations (mutations and fusions) were tracked across paired draws and classified as detected at both draws, early only, or lethal only.

*Driver mutation fates.* Driver short variants and structural variants in the paired cohort were matched at the mutation level across draws (structural variants by gene and partner, the call with the highest allele fraction representing several calls of one gene and partner in a sample) and classified as persistent, emergent or lost, with the CCF proxy at each draw; a mutation was clonal at CCF ≥0.5.

Mutations detected at the early draw were cross-tabulated by early state (clonal or subclonal) and lethal-draw outcome (clonal, subclonal or lost). The provenance of clonal mutations at the lethal draw (present at the early draw or emergent) was summarized per mutation and per patient. Sensitivity analyses repeated the summary at clonal thresholds of 0.4 and 0.6, at copy-neutral loci (no copy-number call for the gene in either draw of the patient), without structural variants and after excluding patients with a TMB-high lethal sample (Supplementary Table S7d).

*ESR1* fusions at the lethal draw were tabulated with co-existing *ESR1* short variants in the same sample across all 57 patients. Per-patient clonal architecture summarized the number of driver mutations, clonal and subclonal mutations, and emergent clonal mutations at the lethal draw. *Late-emerging actionable targets* (OncoKB Level 1–2, breast cancer, in a gene without a Level 1–2 alteration at the early draw) were classified by CCF; focal amplifications have no CCF and were excluded from the clonality summary.

*Clonal sweeps.* Every short variant and structural variant, variants of unknown significance included, was tracked across the two draws of the 24 TF-gated pairs with the CCF proxy at each draw. Absence of a mutation at the other draw was judged informative as in Section 6. Clonal status was read only in lethal samples with TF ≥5% (20 pairs).

A clonal sweep required at least two mutations clonal at death whose absence at the early draw was informative, and was classified as a sweep within a retained trunk (at least one early clonal mutation still clonal at death), a sweep with no early-draw calls, or a sweep in which no early clonal mutation had been seen; partial turnover denoted one informative new clonal mutation, a persistent mutation that rose from subclonal to clonal, or an informative loss of an early clonal mutation in a pair with early TF ≥5%.

Sweeps were related to TMB-high or MSI-high status of the lethal sample with Fisher’s exact test; because a rule that counts new clonal mutations is easier to meet when mutations are many, the fraction of early clonal mutations still clonal at death was also computed per pair. Mutations clonal at death that were undetectable or subclonal at the early draw were listed (Supplementary Table S7f–g).

**9b. Exploratory: *ESR1* mutation dominance and therapy at the lethal draw**

For every lethal sample with an *ESR1* driver short variant (n = 24 of 57 patients; 10 in the TF-gated paired cohort), the relative allele fraction (rAF) was the highest *ESR1* driver VAF divided by the highest short-variant VAF in the sample. Patients were grouped by whether an endocrine-containing regimen was ongoing at, or had ended within 30 days before, the lethal draw (n = 6; only one on an oral SERD) versus chemotherapy, antibody-drug conjugate or other therapy (n = 18), and rAF was compared with a Wilcoxon rank-sum test. The treatment table records regimen classes, not drugs, the groups are small and unadjusted, and reverse causation (detection of *ESR1* mutations prompting a change away from endocrine therapy) is plausible; this analysis is exploratory and hypothesis-generating only.

**9c. Structural variants and mutational anatomy**

*Structural variants.* Structural variants—gene fusions (with a named partner or an intergenic breakpoint) and large genomic rearrangements (intragenic, or with a partner gene)—reported by the assay were catalogued for all 57 patients. An event was identified by gene, partner and genomic position, so that a structural variant detected at both draws was counted once and classified as detected at both draws, early only or lethal only; a per-patient, per-gene summary used the highest allele fraction and OncoKB driver status of any event.

Driver structural variants present at death were expressed as a fraction of all distinct driver events at the lethal draw, and their lethal-draw CCF proxy was computed from the lethal allele fraction. For events detected only at the lethal draw, detectability at the early draw was assessed as for short variants (Section 6; Supplementary Table S2b).

*Mutational anatomy.* Every *ESR1*, *PIK3CA* and *TP53* short variant with a protein change was counted once per patient and draw at its residue, and plotted over protein domains taken from UniProt (P03372, P42336, P04637; for *TP53*, the proline-rich and DNA-binding domains follow standard definitions because UniProt annotates them as interaction regions).

**9d. Sensitivity of the clonality results**

The provenance statistics and clonal sweeps (Section 9) were recomputed from the call set under four alternative TF estimates—the methylation TF without the replacement of Section 2b; the analysis TF floored at the highest VAF (excluding CH-like and focally amplified variants), since a tumor variant cannot exceed the tumor molecule fraction; and twice the highest short-variant VAF and twice the highest driver VAF, which are distorted by CH and by tumors whose clonal drivers are structural or copy-number events and therefore serve as bounds—and, for sweeps, at detection limits of 0.5% and 1% VAF and without Case 205, whose early TF is not corroborated by any somatic call (Supplementary Tables S7e and S7g); the provenance statistics were also recomputed without short variants in CH-capable genes.

Sampling error was propagated with a 95% Wilson interval on each VAF at 1,500, 3,000 and 6,000 unique molecules per position (the assay does not report molecule counts), a clonal call being uncertain when its interval spanned CCF 0.5. The lethal clonal calls in pairs with lethal TF ≥5% were recomputed under eight ploidy and multiplicity scenarios, each applied to every mutation as an upper bound on copy-number error—diploid; genome-doubled with one or two mutant copies; triploid; local gain to three copies with one or two mutant copies; local single-copy loss; copy-neutral LOH—and the calls with a raw proxy between 0.35 and 0.65, where these errors move a call across the threshold, were counted.

**10. Actionability**

Actionable alterations were driver alterations with an OncoKB therapeutic sensitivity level for breast cancer; broad gains and LOH were never counted as actionable. Patient-level actionability was evaluated for Level 1–2, Level 1–3 and Level 1–4 alterations at each draw. Late-emerging actionability was defined as an actionable alteration at the lethal draw in a gene without an actionable alteration at the early draw in the same patient. Target classes were *ESR1* (oral SERDs), PI3K/AKT/PTEN (*PIK3CA*, *AKT1*, *PTEN*), *ERBB2* (HER2-directed therapy), *BRCA1/2* (PARP inhibitors) and other.

**11. Survival**

Overall survival from the early draw was compared between patients above and below the median early-draw TF with Kaplan–Meier estimation and the log-rank test; correlations of TF with survival intervals used Spearman tests, and continuous associations were modeled with Cox regression on log_10_ TF; samples with a TF of zero cannot be log-transformed and were omitted (49 early and 54 lethal samples remained). All patients were deceased at data cutoff. Because inclusion required survival for at least 365 days after the early draw, survival from the early draw is conditioned on that interval, and these survival analyses should be read as descriptive.

**12. Software and reproducibility**

All analyses were performed in R (v4.6.0)^10^ using tidyverse, survival, ComplexHeatmap^11^, patchwork, ggrepel, ggalluvial and ggforce. Wilcoxon tests used the normal approximation with continuity correction; comparisons of four pairs are descriptive, and p-values outside the Benjamini–Hochberg families are nominal. A single command (Rscript run_all.R) regenerates all figures, tables and statistics from the deidentified dataset, and a rendered report of the analysis will accompany the code at formal publication; automated consistency checks assert the reported results. The scripts that built the deidentified dataset from the source export are retained by the authors.

**SUPPLEMENTARY RESULTS**

Section numbers in parentheses refer to the Supplementary Methods above.

**R1. Alternative driver definitions (Supplementary Table S4g; Methods §4 and §6).** Under the primary driver definition, 65 genes carried at least one event in the 24 paired patients and none reached q < 0.25; cell cycle and endocrine/growth-factor were the only enriched pathways. Restricting drivers to OncoKB-annotated variants (62 genes) gave the same two pathways with a stronger endocrine/growth-factor signal (exact McNemar p = 0.022; q = 0.056 after BH correction across the five pathways). Counting any non-synonymous alteration in an OncoKB cancer gene, variants of unknown significance included (104 genes), enriched four pathways (cell cycle, endocrine/growth-factor, chromatin and DNA repair), as did all gene-level alterations, because short variants accumulate genome-wide as tumor fraction and mutation burden rise.

Adding broad gains as gene-level events produced four genes at q < 0.25 (*RAD51C*, *ESR1*, *BRIP1*, *EGFR*); adding LOH produced five (*ATM*, *ESR1*, *BRCA1*, *RAD51B*, *RB1*); and counting all calls produced 33, with DNA repair among the enriched pathways. These signals arise because a single arm-scale event is counted once for every panel gene on that arm, and because broad gains and LOH are the readouts most dependent on tumor fraction; they are absent when arm-scale events are analyzed per arm within TF strata (R4).

**R2. Random gene-set calibration (Supplementary Table S4e; Methods §6).** For each pathway, 1,000 random gene sets of the same size were drawn from the 102 OncoKB cancer genes with at least one driver event in the paired cohort. The observed cell-cycle enrichment (p = 0.0078) was matched or exceeded by 1.4% of random sets (empirical p = 0.014; 9.0% of random sets reached p < 0.05), whereas the endocrine/growth-factor enrichment (p = 0.065) was matched by 13% (empirical p = 0.13; 7.5% of random sets reached p < 0.05). DNA repair (empirical p = 0.79), PI3K/AKT/PTEN (0.50) and chromatin (0.42) were indistinguishable from random sets.

Prevalence-weighted sampling gave empirical p = 0.010 (cell cycle) and 0.12 (endocrine/growth-factor); sampling from all 409 OncoKB genes with any call, a pool in which most genes cannot contribute a driver event, gave anticonservative values (0.001 and 0.027). Under the OncoKB-only definition the empirical p-values were 0.022 (cell cycle) and 0.048 (endocrine/growth-factor), and under the any-alteration definition 37% of random gene sets reached p < 0.05, confirming that the latter definition is non-specific.

**R3. Tumor-fraction gates, detectability-aware analysis and robustness scenarios (Supplementary Tables S4d and S4f, Supplementary Figure S3; Methods §6).** Pathway enrichment depended on the TF gate. At a 0.5% gate (29 pairs), cell cycle (14% to 52%; 11 gained, 0 lost; q = 0.005) and endocrine/growth-factor (34% to 76%; 14 gained, 2 lost; q = 0.010) were both enriched, and without a gate (57 patients) all five pathways were (q ≤ 0.022), whereas at 2% (18 pairs) and 5% (16 pairs) gates no pathway reached q < 0.25 (cell cycle q = 0.45 and 0.48; endocrine/growth-factor q = 0.45 and 0.48).

*ESR1* had the most patients gaining at every gate and the lowest p at 0.5%, 1% and without a gate; at the 2% and 5% gates *FGFR1* had the lowest p (0.125; 4 gained, 0 lost). In the detectability-aware analysis of the 55 patients with a TF at both draws, 2 of the 19 patients gaining a cell-cycle driver and 1 of the 30 gaining an endocrine/growth-factor driver were informative, and no gene or pathway reached significance.

Among the robustness scenarios, both pathway signals were unchanged after removing short variants in canonical CH genes (q = 0.039 and 0.16); cell cycle survived restriction to the 22 breast cancer deaths (q = 0.078) whereas endocrine/growth-factor did not (q = 0.27); among the 15 pairs without a TMB-high lethal sample, endocrine/growth-factor was enriched (q = 0.16) and cell cycle was not (q = 0.31); and restricted to short variants and structural variants, the readouts least dependent on tumor fraction, neither pathway was enriched (q = 0.47 each), with cell-cycle gains falling from 8 to 3 patients because focal amplifications (*MDM2*, *CCND1*, *CCND2*) accounted for 5 of the 8 newly altered patients.

**R4. Copy number, LOH and hypermutation at matched tumor fraction (Supplementary Table S6a–f, Supplementary Figure S4; Methods §7).** Detection depended on TF. Among the 111 samples with a reported TF, short variants were detected in 92% of samples at TF ≤1% and in every sample above 5%, whereas broad gains were detected in 3% at ≤1% and 93% at 5–10%, LOH in no sample below 10% and in every sample above 40%, and TMB-high calls in no sample at ≤1%.

Within readout-specific strata, the lethal excess of broad gains (TF ≥5%; median 3 versus 8 arms), focal CNAs (TF ≥20%; 6 versus 8.5 genes) and LOH (TF ≥20%; 1 versus 8 arms) was not significant after TF adjustment (rate ratios 1.3, 1.1 and 2.4; q = 0.55–0.65), nor was TMB-high status (1 of 5 versus 12 of 34; odds ratio 1.7; q = 0.65). No arm event reached q < 0.25 by exact Cochran–Mantel–Haenszel test stratified by TF bin (smallest p = 0.11). On arms with an LOH call, heterozygous germline SNV allele fractions deviated from 50% by a median of 16.4 VAF points (77 sample–arms), close to the 15.7 expected for single-copy loss with LOH, versus 7.8 on gained arms and 3.2 on arms without a call.

Arms gained rose from 7% to 21% of the 41 assessed arms (94 acquired, 29 lost; p = 0.047), but the 6 pairs whose TF changed less than twofold acquired fewer arms than they lost (13 versus 18), and acquisition tracked the TF ratio (Spearman rho = 0.72).

Focally amplified genes rose from a median of 1 to 6 (91 acquired, 19 lost; p = 0.023); this acquisition also tracked the TF ratio (rho = 0.74), with 16 acquired and 11 lost in the TF-stable pairs and a median of 6 at the early and 5 at the lethal draw in the 4 pairs with TF ≥20% at both draws; counted as chromosome arms carrying a focally amplified gene, the median rose from 1 to 3.5 (p = 0.029).

In the 4 LOH-eligible pairs, 14 arm-level LOH events were acquired and 1 lost (p = 0.18), 10 of them in Case 250; the fraction of arms with a gain or LOH rose from 27% to 35% (p = 0.79). Of 74 early arm gains in the 16 pairs, 45 (61%) were retained to death (44 of 62, 71%, excluding Case 243, which retained 1 of 12), as were 15 of 16 early LOH events and 24 of 43 early focal amplifications. Driver amplifications of *FGFR1* (4 gained, 0 lost), *MDM2* (2, 0), *MDM4* (2, 0), *MYC* (2, 0) and *CCND2* (1, 1) were acquired in the 16 pairs.

Completion of an early-draw mutation by later LOH was not observed: of the 14 mutation-plus-LOH events at the lethal draw in the 24 pairs, only 5 had an early draw with TF ≥20%; in 2 the mutation and the LOH were already present early, and in 3 both were new at death, each with a subclonal mutation.

Biallelic inactivation in the dominant clone (6 homozygous deletions and 10 clonal mutations with LOH) was present in 11 of 34 samples with TF ≥20%. LOH with only a subclonal mutation (CCF 0.003–0.48) was the only biallelic evidence in 8 more samples. Of 1,366 emergent events in the paired cohort, 12% were broad arm gains and 9% arm-level LOH; among 236 emergent driver events, 52% were truncating and 17% focal amplifications (Supplementary Figure S4B).

**R5. Hypermutation and APOBEC enrichment (Supplementary Table S6g–i, Supplementary Figure S5; Methods §8).** Among 39 patients with TMB reported at both draws, median TMB rose from 6.4 to 13.2 mutations per megabase (paired Wilcoxon p = 9×10⁻⁶), TMB-high status was gained by 9 patients and lost by 1 (p = 0.021), and TMB correlated with tumor fraction (Spearman rho = 0.48, p = 1×10⁻⁶).

Of the 43 ESR1 driver SNVs at the lethal draw (patient–mutation pairs), 6 were C>T or C>G substitutions at TpCpW (E380Q in 5 patients and L469V in 1); D538G, Y537S, Y537N, Y537C and the L536 substitutions are T>C, T>G or T>A changes, which APOBEC enzymes do not generate.

Among samples with at least 10 C>T/C>G SNVs, APOBEC enrichment relative to the flanking sequence^8^ (E ≥2 and q < 0.05) was present in 4 of 8 early samples (median E = 3.0), 10 of 14 TMB-high lethal samples (median E = 3.4) and 3 of 9 TMB-low lethal samples (median E = 1.9).

Emergent SNVs at the lethal draw were not enriched for APOBEC context relative to persistent SNVs (30.5% versus 24.5% of 758 and 151 SNVs; odds ratio 1.35, p = 0.17), nor were emergent driver SNVs (29% versus 36%; p = 0.44), SNVs within TMB-low lethal samples (16% versus 8%; p = 0.18) or within TMB-high samples (33% versus 35%; p = 0.81); at the patient level the median APOBEC fraction was 0.18 for emergent and 0.13 for persistent variants (15 patients; p = 0.45). Among driver SNVs within TMB-high lethal samples, emergent variants were, if anything, less often in APOBEC context than persistent ones (30% versus 52%; odds ratio 0.40, p = 0.058). Hypermutated samples therefore supplied most emergent variants (82%) without a detectable shift in the mutational context of the variants that emerged.

**R6. Clonality: patient-level and variant-level comparisons, driver mutation fates, late-emerging targets and clonal sweeps (Supplementary Table S7a–g, Supplementary Figure S7; Methods §9, §9d and §10).** In the primary comparison of per-patient median CCF (22 patients with both emergent and persistent short variants), emergent variants had a median CCF of 0.020 versus 0.63 for persistent variants (paired Wilcoxon p = 4×10⁻⁵); at the variant level (919 versus 188 variants) the medians were 0.018 and 0.82, with 4.9% versus 66% at CCF ≥0.5. The contrast held for driver variants (18 patients; 0.029 versus 0.93; p = 3×10⁻⁴), at copy-neutral loci (p = 4×10⁻⁵), excluding TMB-high samples (14 patients; p = 0.001) and among the 391 emergent variants (43%) that would have been detectable at the early draw at the same CCF (20 patients; 0.17 versus 0.63; p = 0.003).

Of 307 driver mutations in the paired cohort, 70 persisted (55 clonal at both draws), 42 were lost (median early CCF 0.04) and 195 emerged (median CCF 0.019; 160, 82%, below 0.1; 6 clonal); two patients, Cases 205 and 243, acquired a clonal driver. Of 60 mutations clonal at the early draw, 55 (92%) remained clonal; of 52 subclonal mutations, 3 (6%) became clonal, 10 remained subclonal and 39 (75%) were lost, 31 of them at a lethal-draw TF at which they would have been detected. Emergent driver variants were no more clonal than the other emergent short variants (median CCF 0.017 versus 0.018, p = 0.25; per-patient medians 0.027 versus 0.017 in 21 patients, p = 0.63): the CCF distribution gives no evidence that emergent drivers expanded more than other emergent variants.

The provenance result was robust (Supplementary Table S7d–e). The share of clonal mutations at death present at the early draw was 87% and 93% at clonal thresholds of 0.4 and 0.6, 92% at copy-neutral loci, 90% without structural variants, 100% without TMB-high patients, 84–95% across alternative TF estimates and 91% without short variants in CH-capable genes. Under sampling error at 3,000 molecules per position, 52 of the 57 confident clonal calls (91%) were present early. The ploidy and multiplicity scenarios changed at most 7.6% of the 250 lethal driver calls, and 5.6% had a raw proxy between 0.35 and 0.65. Because mutations can be tracked only if detected at the early draw, and 20 of the 24 early draws had TF below 20%, the 52 early subclonal mutations are a detection-limited sample biased toward higher CCF.

Among the 20 pairs with lethal TF ≥5%, 5 met the sweep definition, 7 showed partial turnover and 8 were stable; the four pairs with lethal TF <5% were not assessable. Retention of the early clone did not differ: across the 20 pairs, 104 of 123 early clonal mutations (85%) were still clonal at death, with a median per pair of 96% in the hypermutated or MSI-high pairs and 80% in the others (p = 0.97).

The count was unchanged with the methylation TF as reported or floored at the highest VAF; it fell to 4 at a 0.5% detection limit (p = 0.026), to 3 at 1% (p = 0.074) and to 4 without Case 205 (p = 0.018), and under the cruder mutation-anchored TF estimates to 3 and 2, without a significant association with hypermutation (p = 0.55 and 1; Supplementary Table S7g).

Cases 243 and 199 met the definition under every estimate in which they were assessable. Case 205 had no somatic call at the early draw and 10 informative new clonal mutations at death. In Case 199, the dominant early clone (*CYLD* S159C, *NOTCH2* R1630L) stayed clonal while *ESR1* G415_C417del, *SETD2* P1184R, *ZFHX3* L525F and *FH* S35L became clonal at expected early VAFs of 1.7 to 3.2%; with the methylation TF as reported, the pair read as a sweep in which no early clone had been seen. The other two sweeps were Cases 202 and 81.

Across the 20 assessable pairs, 46 mutations were clonal at death but undetectable (39) or subclonal (7) at the early draw; 8 were drivers (Cases 205, 243 and 81), the ninth driver mutation that became clonal in the driver analysis above lying in Case 31, whose lethal TF was below 5%.

**R7. Polyclonality sensitivity analyses and the clonal-hematopoiesis screen (Supplementary Tables S3a–b and S7h, Supplementary Figure S1; Methods §7b and §9).** Twelve of 24 patients carried two or more distinct driver mutations of the same gene at the lethal draw, and in 11 (46%) at least one pair of mutations had CCFs compatible with independent clones: *ESR1* in 5 patients (up to 4 mutations), *TP53* in 2 (of 3 patients with multiple *TP53* mutations), and *ZFHX3*, *ERBB2* and *PTEN* in 2 each.

Among the 15 patients without a TMB-high lethal sample, 7 (47%) were polyclonal, and counting all short variants and structural variants (variants of unknown significance included) 16 of 24 (67%) were. Excluding *TP53* left the polyclonal count unchanged (11). The 244 assay-flagged putative-CH calls were dominated by *DNMT3A* (91), *TET2* (30), *PPM1D* (16) and *CHEK2* (10). In the tumor-fraction scaling screen, 253 unflagged short variants were detected at both draws; 127 were testable (TF rising at least 4-fold), their VAF ratios correlated with their TF ratios (rho = 0.45), and 41 were CH-like (VAF rising at most 1.5-fold), including 7 drivers, none in *TP53*; as a positive control, 20 of 33 testable assay-flagged CH calls were CH-like. Removing the 41 CH-like variants left *TP53* enrichment (3 gained, 1 lost; p = 0.63) and the numbers of patients with multiple mutations of one gene (12) and with polyclonal mutations (11) unchanged.

Without CH-capable genes the pathway results were unchanged or stronger: cell cycle rose from 17% to 50% of patients (8 gained, 0 lost; p = 0.008) in every scenario but the removal of every short variant below 1% VAF (6 gained, 0 lost; p = 0.031), and endocrine/growth-factor reached p = 0.022–0.065, its gains coming from *ESR1*, *ERBB2* and *FGFR1* events; gene-level results for *ESR1*, *RB1* and *FGFR1* were unchanged.

*TP53* multiplicity concentrated in heavily treated patients: Case 264 carried 14 *TP53* variants at the lethal draw, 13 below 1% VAF and one with a CCF proxy above 0.25, after eight chemotherapy regimens, and Case 246 six lesions, all at VAF ≤0.55%, whereas three of the seven *TP53* variants of Case 86 had CCF proxies of 0.43 to 1.0, too abundant for typical CH.

**R8. *ESR1* fusions, *ESR1*–MAPK co-occurrence and *ESR1* mutation dominance (Supplementary Tables S2b and S7i; Methods §9 and §9b).** *ESR1* fusions were detected in 7 of 57 patients (12%) at the lethal draw and in none at the early draw (11 events). Nine events in 5 patients were OncoKB-annotated drivers; a *PLEKHG1* fusion (annotated as inconclusive) and an intergenic rearrangement (no named partner) were not driver events. In 4 of the 7 patients the fusion co-existed with *ESR1* short variants in the same sample, OncoKB-annotated in two (Cases 126 and 206); the fusion itself was an OncoKB driver in Cases 135 and 206 only.

Among the 28 patients with any *ESR1* driver at the lethal draw, 5 (18%) carried a driver fusion. Fusion allele fractions ranged from 0.06% to 16.6%. The assay output gives a genomic coordinate but not the exons joined by each fusion, so the loss of the ligand-binding domain characteristic of *ESR1* fusions is inferred from the literature rather than observed.

At the lethal draw, *ESR1* and MAPK-pathway driver alterations co-occurred in 7 of 57 patients (21 *ESR1* only, 10 MAPK only, 19 neither; odds ratio 0.64, p = 0.56). Among clonal alterations (CCF ≥0.5), 9 patients had a clonal *ESR1* driver and 9 a clonal MAPK driver, but none had both (0 observed versus 1.4 expected; p = 0.33), a pattern consistent with, but not demonstrating, alternative resistance routes in separate clones.

In the exploratory dominance analysis, 24 patients had an *ESR1* driver short variant at the lethal draw; the relative allele fraction of the top *ESR1* mutation was lower in the 6 patients receiving endocrine-containing therapy at the lethal draw (median 0.016; *ESR1* the top-ranked variant in none) than in the 18 receiving chemotherapy, an antibody-drug conjugate or other therapy (median 0.17; top-ranked in 2; p = 0.042).

**R9. Therapy exposure and driver status (Supplementary Table S1c–d; Methods §6b).** Across all 57 patients, the 28 with an *ESR1* driver at the lethal draw had spent a median of 493 days on endocrine-containing regimens since metastatic diagnosis, versus 247 days for the 29 without (p = 0.011; TF-adjusted odds ratio 1.24 per 100 days, 95% CI 1.06–1.51, p = 0.017, in the 55 patients with a lethal-draw TF).

The 23 patients with a cell-cycle driver at the lethal draw had spent a median of 254 days on CDK4/6 inhibitor-containing regimens versus 239 days for the 34 without (p = 0.94; TF-adjusted odds ratio 0.97, 0.77–1.21, p = 0.77). Within the 24 TF-gated pairs, emergent *ESR1* drivers (8 patients) were not associated with endocrine-therapy days between draws (median 270 versus 137; p = 0.37; TF-adjusted p = 0.46) or with the fraction of the interval on endocrine therapy (p = 0.31), and emergent cell-cycle drivers (8 patients) were not associated with CDK4/6 inhibitor days (median 108 versus 163; p = 0.65; TF-adjusted p = 0.71) or fraction (p = 0.48).

**R10. Variants of unknown significance (Supplementary Table S2c; Methods §9).** At the lethal draw, OncoKB cancer genes carried 1,205 short variants of unknown significance in 57 patients, compared with 455 driver short variants in 56 patients. Variants of unknown significance arose more often in TMB-high samples (73% versus 59%), with a similar fraction of SNVs in APOBEC context (33% versus 30%) and similar allele fractions (median VAF 0.44% versus 0.55%). Three protein changes recurred in two patients each: *ESR1* G415_C417del, *KAT6B* E1073del and *MAP2K1* R96K.

**R11. Tumor fraction and survival (Supplementary Table S3c–e, Supplementary Figure S2; Methods §11).** Overall survival from the early draw did not differ between patients with early TF above and below the cohort median (median 888 versus 1,078 days; log-rank p = 0.14; Spearman rho = −0.16, p = 0.25; Cox hazard ratio 1.28 per log_10_ unit of TF, 95% CI 0.97–1.69, p = 0.085). Lethal-draw TF was inversely correlated with time from the lethal draw to death (rho = −0.40, p = 0.002; hazard ratio 1.29 per log_10_ unit, 0.92–1.81, p = 0.14).

The methylation TF agreed with the mutation data (Supplementary Figure S2, Supplementary Table S3e; Supplementary Methods §2b): the highest short-variant VAF tracked it (Spearman rho = 0.88), as did germline allelic imbalance (rho = 0.79). Above 1% TF the highest VAF lay between TF/4 and 1.5 × TF in 86% of samples (82% at 1–5%, 87% at 5–20% and 88% above 20%), with a median ratio of highest VAF to TF of 0.79 (interquartile range 0.54–1.1; 0.5 is expected for a clonal heterozygous mutation at a diploid locus and 1 with LOH), whereas below 1% the score was not quantitative: in 83% of such samples a variant exceeded 1.5 × TF, often a non-tumor clone. Underestimation of the TF inflates the CCF proxy and can move a subclonal mutation across the clonal threshold; the alternative TF estimates address this (Supplementary Tables S7e and S7g).

**R12. Structural variants and mutational anatomy (Supplementary Table S2b, Supplementary Figure S6; Methods §9c).** The 64 structural-variant calls represented 58 distinct events (25 gene fusions, 33 large genomic rearrangements) in 27 patients: 11 at the early draw and 53 at the lethal draw, 47 of them lethal only. Six were detected at both draws, all but one rising in allele fraction, and five were early only. Of the 47 lethal-only events, 20 were in the TF-gated pairs and 9 of these would have been detectable at the early draw at their lethal cancer-cell fraction; of the 11 *ESR1* fusions, 1 (Case 374). At the lethal draw 38 structural variants in 21 patients were OncoKB drivers (6.2% of 612 distinct driver events; median CCF proxy 0.10), six of them clonal.

*ESR1* carried 31 distinct mutations (27 missense, 4 in-frame) at 24 residues in 30 patients, 26 of them in the ligand-binding domain. *PIK3CA* carried 17 distinct mutations at 15 residues in 24 patients and *TP53* 53 distinct mutations (35 missense, 17 truncating, 1 in-frame) at 45 residues in 28 patients; truncating *TP53* mutations were present in 5 patients at the early draw and 11 at death.

**SUPPLEMENTARY FIGURE LEGENDS**

**Supplementary Figure S1.** Clonal hematopoiesis. (A) Variant allele fraction at the early and lethal draws of the assay-flagged clonal-hematopoiesis (CH) variants detected at both draws (dashed line, identity). (B) Tumor-fraction scaling of variants detected at both draws: log_2_ ratio of lethal to early VAF against the log_2_ ratio of lethal to early tumor fraction, for somatic variants in CH-prone genes (red) and in other genes (grey), with assay-flagged CH variants as a control (purple); dashed line, the proportional scaling expected of tumor-derived variants; shaded, the CH-like region (TF ratio ≥4 and VAF ratio ≤1.5), with CH-like variants drawn as crosses.

**Supplementary Figure S2.** Concordance of the methylation tumor fraction with the mutation data. (A) Highest short-variant VAF versus methylation TF in every sample (dotted line, VAF = TF/2 for a clonal heterozygous mutation at a diploid locus; dashed line, VAF = TF); (B) germline SNP allelic imbalance (90th percentile across arms of the per-arm median deviation from 50%) versus methylation TF (dashed line, deviation expected on an arm with single-copy loss and LOH). Colors in A and B give the concordance of the methylation TF with the mutation data. Open symbols, early draw; filled symbols, lethal draw; samples with TF ≤0.02% are drawn at the left edge.

**Supplementary Figure S3.** Robustness of pathway-level convergence: patients gaining and losing a pathway driver and the FDR q (exact McNemar test, Benjamini–Hochberg) in the primary analysis (24 TF-gated pairs), with short variants in CH-capable genes removed, with breast cancer deaths only, excluding TMB-high lethal samples, with short variants and structural variants only, at TF gates of 0.5%, 2% and 5%, and in all 57 patients without a gate; color, −log_10_ q; bold, q < 0.25.

**Supplementary Figure S4.** Tumor-fraction dependence of copy-number readouts: (A) proportion of samples with at least one call of each readout by tumor fraction; (B) classes of emergent alterations (lethal-draw events not detected at the early draw; broad gains and LOH counted once per chromosome arm) in the 24 TF-gated pairs, for all events and for driver events.

**Supplementary Figure S5. Substitution spectra and APOBEC enrichment.** (A) SNV substitution spectra at the early draw and in TMB-high and TMB-low lethal samples (numbers of SNVs under each bar), with the APOBEC TpCpW fraction compared between TMB-high and TMB-low lethal samples. (B) APOBEC enrichment per sample (TCW context relative to the flanking sequence) against TMB, for samples with at least 10 C>T/C>G SNVs (blue, early; red, lethal; filled, APOBEC-enriched, E ≥2 and q < 0.05; open, not enriched); dashed line, enrichment 2; dotted line, 20 mutations/Mb.

**Supplementary Figure S6. Mutations of PIK3CA and TP53 by residue.** Lollipop plots of (A) *PIK3CA* and (B) *TP53* mutations in all 57 patients: patients per residue at the early draw (above) and at the lethal draw (below), for every short variant with a protein change whether or not it is a driver, colored by class, over protein domains from UniProt (the *TP53* proline-rich and DNA-binding domains follow standard definitions); residues mutated in two or more patients are labeled. The *ESR1* plot is Figure 5F.

**Supplementary Figure S7.** Further cases. (A–C) Trajectories of every short variant and structural variant from the early to the lethal draw, drawn as in Figure 6B–E, in three further cases: (A) Case 205, clonal replacement with no somatic call at the early draw; (B) Case 212 (outside the TF-gated pairs), four *ESR1* fusions, three *RET* fusions, a *BRCA1* rearrangement and a *GATA3* frameshift emerging, with unreliable early-draw CCFs at 0.3% TF; (C) Case 374, a clonal *ROS1*–*THEMIS* fusion persisting at both draws while an *ESR1* fusion and two *NTRK3* fusions emerge, drawn in grey because their partners are intergenic (with *FGFR1* and *MDM4* amplification, not shown). (D–E) Extreme intra-patient heterogeneity at the lethal draw: every distinct driver mutation in genes carrying three or more distinct driver short variants or structural variants in one lethal sample, in the six most extreme patients (D, Cases 243 and 86; E, Cases 264, 220, 126 and 212; all *ESR1* events of Cases 126 and 212 included), one lollipop per mutation at its CCF proxy (dashed line, CCF 0.5; filled circles, driver short variants; open circles, *ESR1* variants of unknown significance; triangles, structural variants; purple, detected at both draws; red, emergent; grey, early draw uninformative because the patient lies outside the TF-gated pairs).

**SUPPLEMENTARY TABLES**

Supplementary Tables S1–S7 are provided as one Excel workbook, a Key sheet followed by one sheet per table, on which the parts of a table (a, b, c …) are stacked and lettered as cited; the Key sheet lists every part with the row at which it starts and gives the conventions, units and column definitions.

**Supplementary Table S1.** Patients and treatment.

**Supplementary Table S2.** Somatic alterations.

**Supplementary Table S3.** Clonal hematopoiesis, tumor fraction and survival.

**Supplementary Table S4.** Driver prevalence, paired enrichment and robustness.

**Supplementary Table S5.** Actionable alterations and actionability summaries (OncoKB levels).

**Supplementary Table S6.** Copy number, LOH, TMB and APOBEC.

**Supplementary Table S7.** Clonal architecture.
