## Supplementary Figures for "Convergent genomic evolution from early to lethal HR+/HER2−metastatic breast cancer"


***Priedigkeit et al***




**Supplementary Figure S1.** Clonal hematopoiesis...2

**Supplementary Figure S2.** Concordance of the methylation tumor fraction with the mutation data...3

**Supplementary Figure S3.** Robustness of pathway-level convergence...4

**Supplementary Figure S4.** Tumor-fraction dependence of copy-number readouts...5

**Supplementary Figure S5.** Substitution spectra and APOBEC enrichment...6

**Supplementary Figure S6.** Mutations of PIK3CA and TP53 by residue...7

**Supplementary Figure S7.** Further cases...8

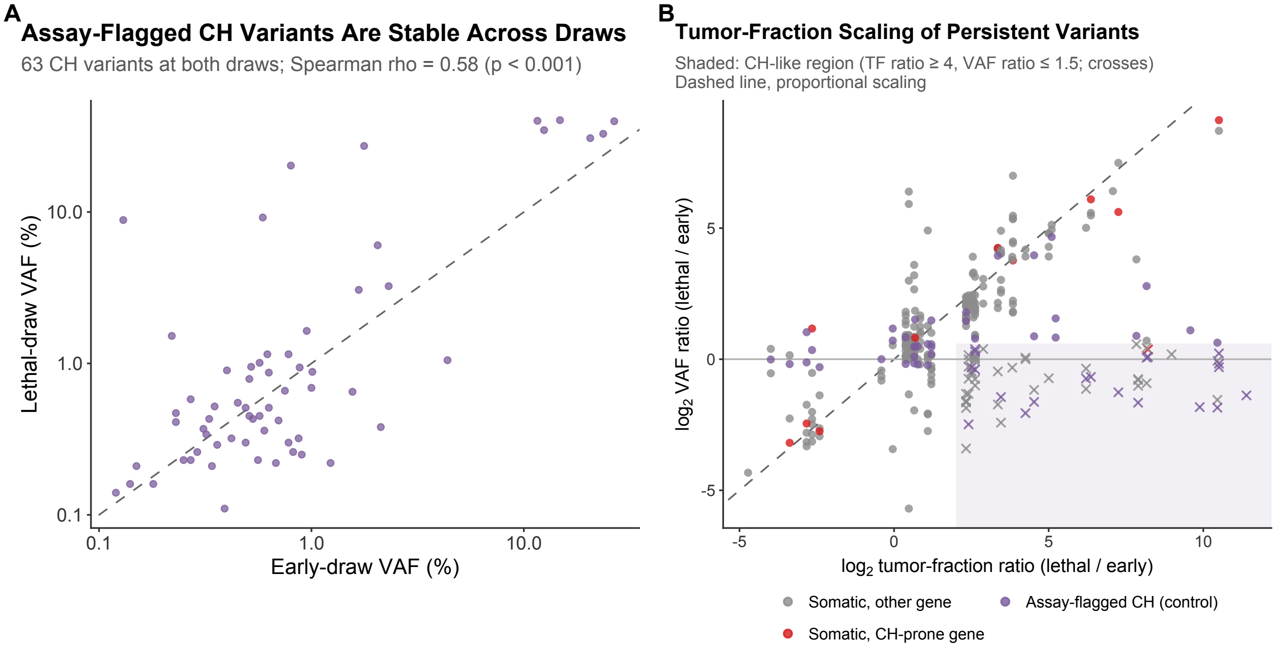


**Supplementary Figure S1. Clonal hematopoiesis.**
(A) Variant allele fraction (VAF) at the early and lethal draws of the assay-flagged clonal hematopoiesis (CH) variants detected at both draws. (B) Change in VAF against change in tumor fraction between draws for variants detected at both; shaded, the region of variants that behave like clonal hematopoiesis (tumor fraction [TF] rose at least 4-fold, allele fraction at most 1.5-fold).

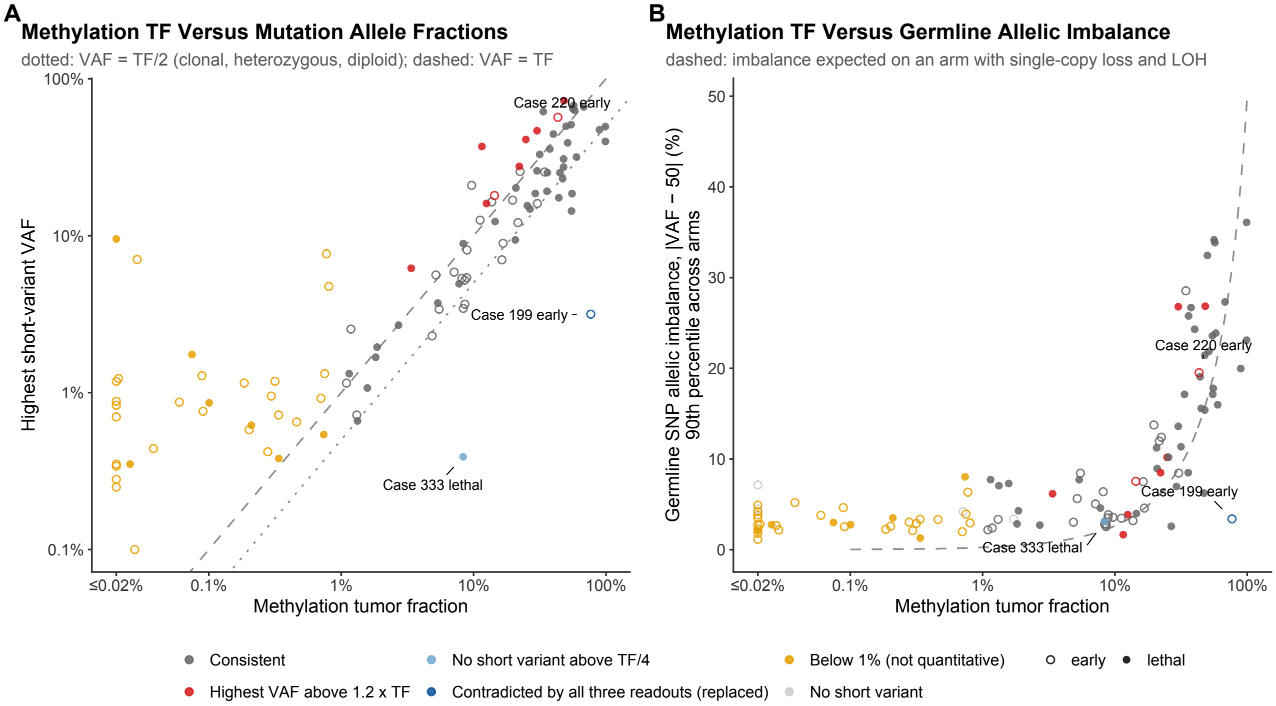


**Supplementary Figure S2. Concordance of the methylation tumor fraction (TF) with the mutation data.**
(A) Highest short-variant allele fraction (VAF) versus methylation tumor fraction in every sample. (B) Germline allelic imbalance versus methylation tumor fraction.

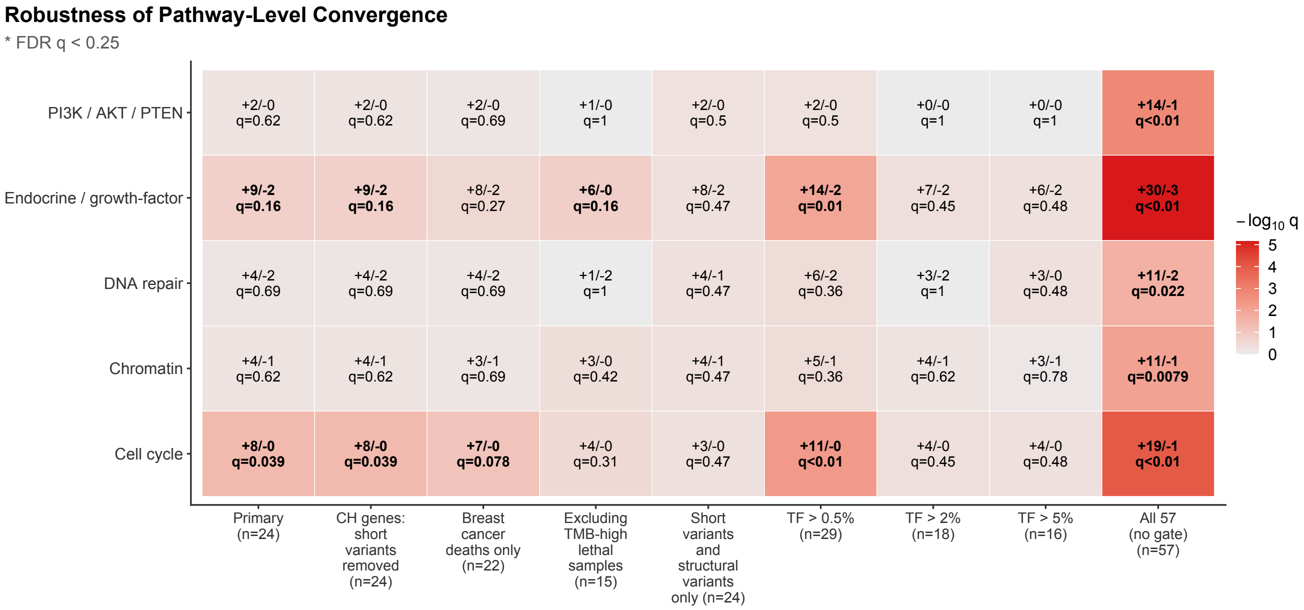


**Supplementary Figure S3. Robustness of pathway-level convergence.**

Patients gaining and losing a pathway driver, with the false discovery rate (FDR) q, in the primary analysis, under sensitivity scenarios and at other tumor fraction (TF) gates.

Abbreviations: TMB, tumor mutational burden.

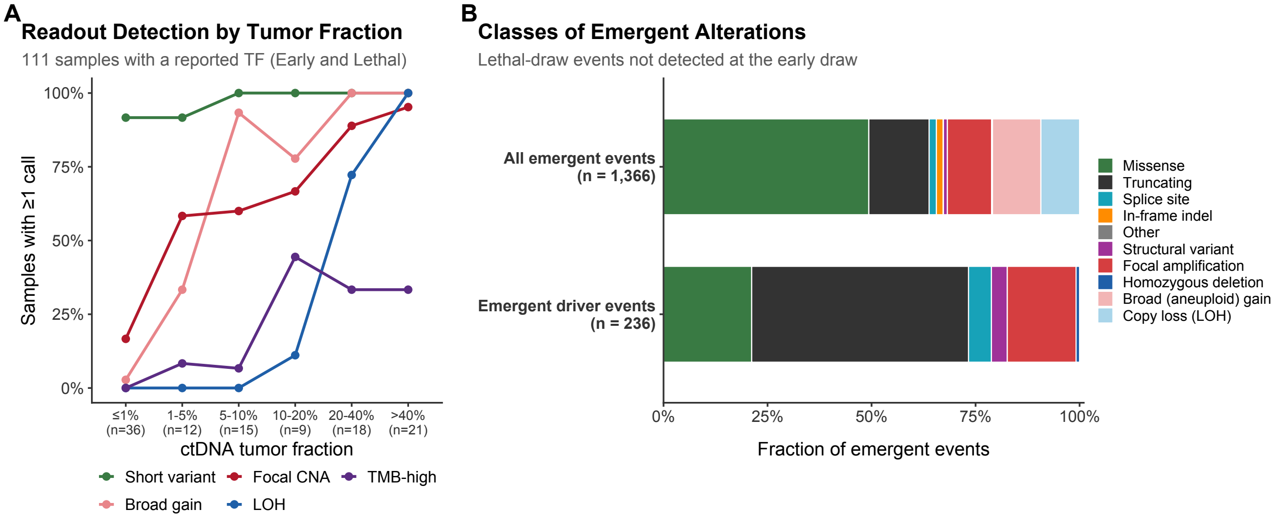


**Supplementary Figure S4. Tumor fraction (TF) dependence of copy-number readouts.**
(A) Proportion of samples with at least one call of each readout, by tumor fraction. (B) Classes of emergent alterations in the 24 TF-gated pairs, for all events and for driver events.

Abbrevations: ctDNA, circulating tumor DNA; CNA, copy-number alteration; TMB, tumor mutational burden;LOH, loss of heterozygosity.

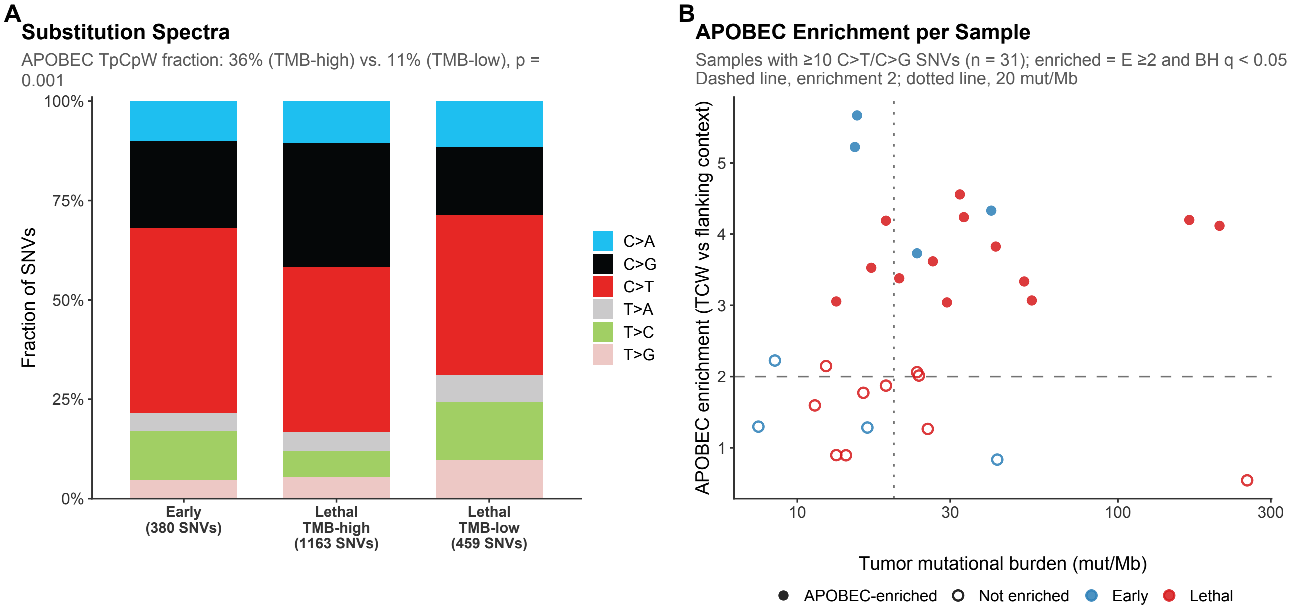


**Supplementary Figure S5. Substitution spectra and APOBEC enrichment.**
(A) Single nucleotide variant (SNV) substitution spectra at the early draw and in TMB-high and TMB-low lethal samples.
(B) APOBEC enrichment per sample against tumor mutational burden.

Abbreviations: TMB, tumor mutational burden.

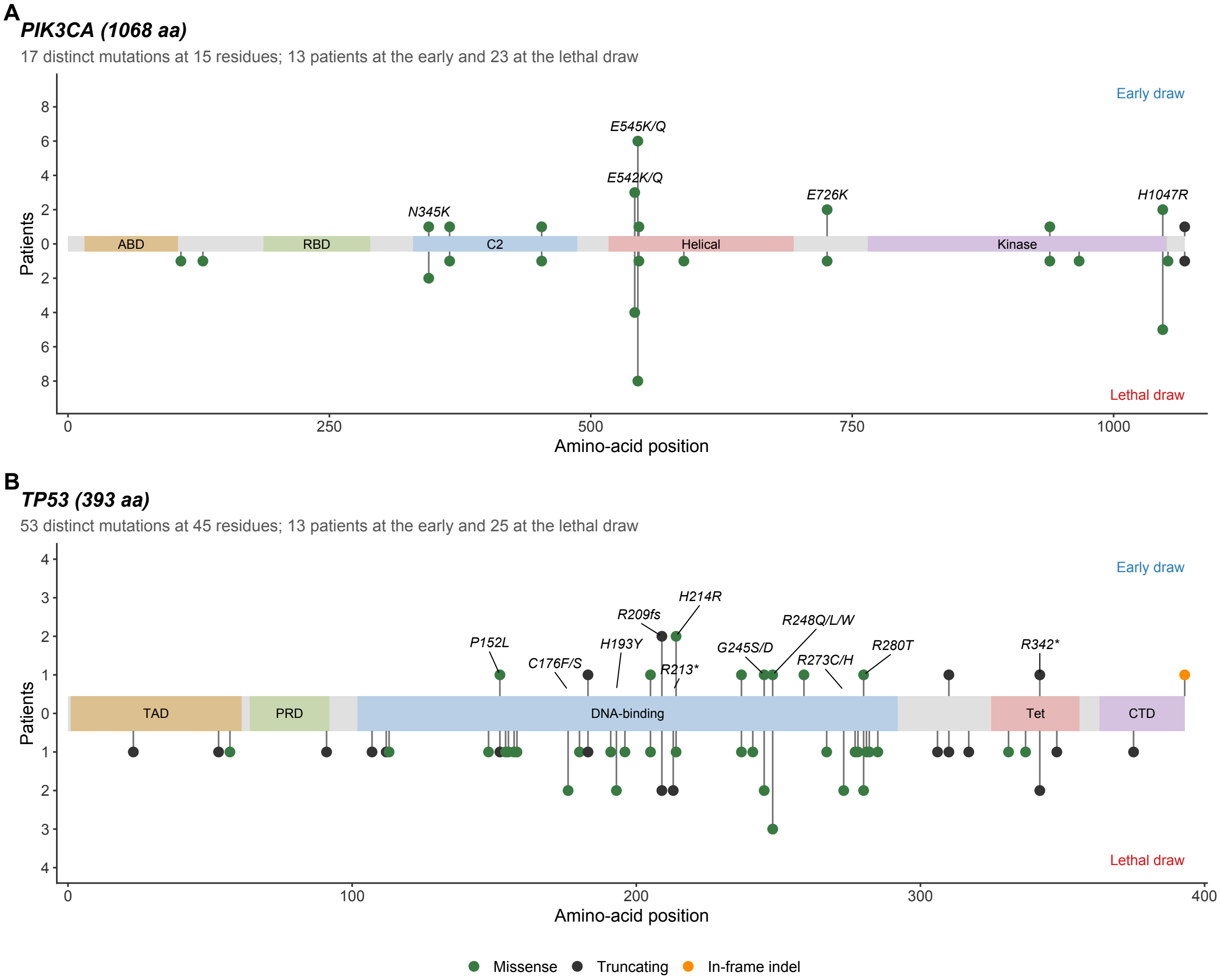


**Supplementary Figure S6. Mutations of PIK3CA and TP53 by residue.**
Patients per residue at the early draw (above) and at the lethal draw (below) in all 57 patients, for (A) PIK3CA and (B) TP53.

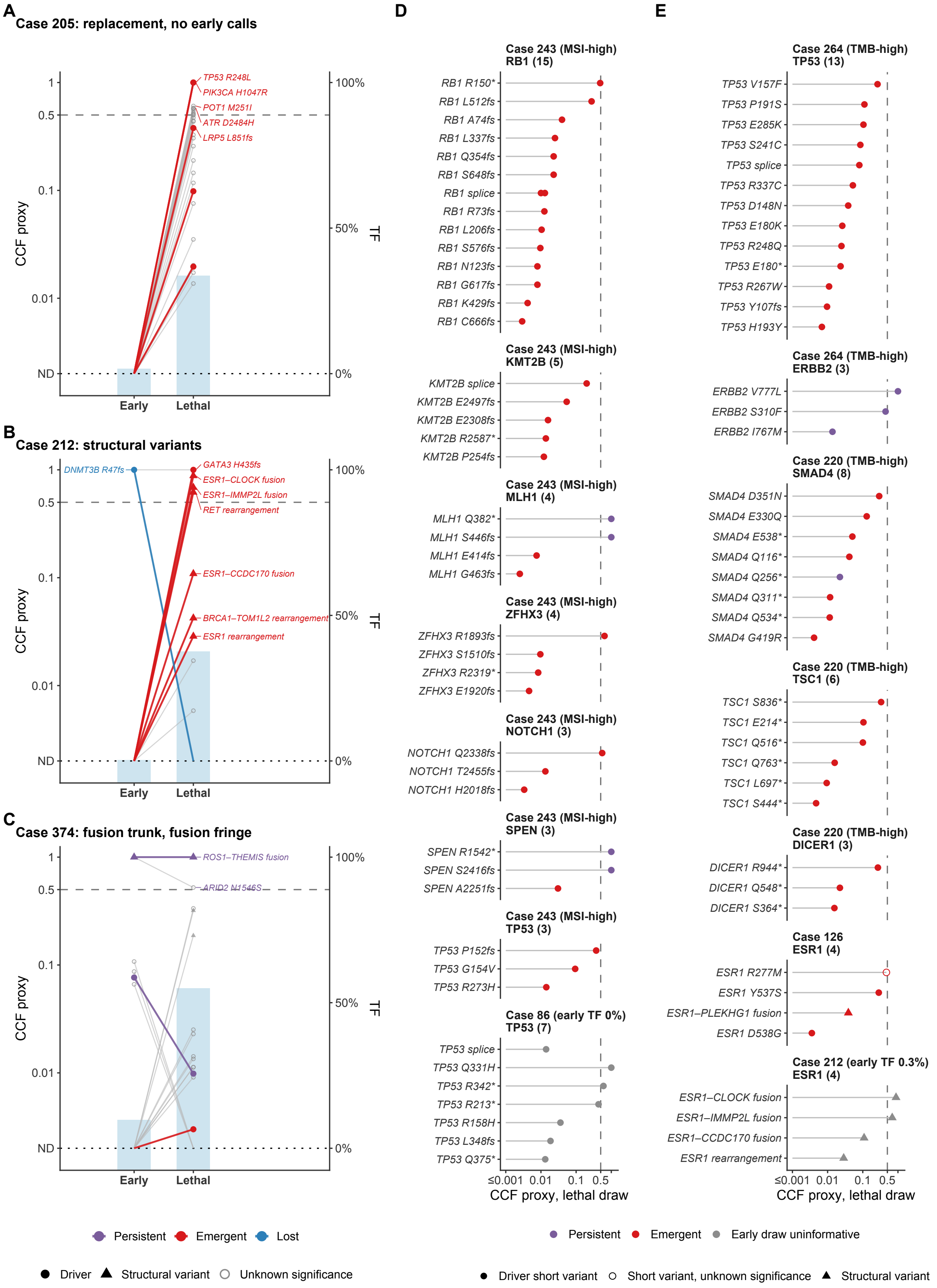



**Supplementary Figure S7. Further cases.**
(A-C) Trajectories of every short variant and structural variant from the early to the lethal draw in Cases 205, 212 and 374. (D-E) Every driver mutation in genes carrying three or more in one lethal sample, in the six patients with the most extreme heterogeneity.

Abbreviations: CCF, cancer-cell-fraction; TF, tumor fraction.
